# Protein corona reshapes membrane fusion competence, intracellular trafficking and functional response of SORT LNPs

**DOI:** 10.64898/2026.12.16.774559

**Authors:** Sara V. Bleshøy, Marcus W. Dreisler, Georgios Kyriakakis, Konstantinos Tsolakidis, Nikos S. Hatzakis

## Abstract

Lipid nanoparticles (LNPs) are a leading platform for therapeutic nucleic acid delivery, yet extrahepatic targeting and limited endosomal escape continue to pose major challenges for broader clinical application. Selective organ targeting (SORT) LNPs can modulate organ tropism through endogenous targeting mechanisms, largely mediated by protein corona (PC) formation. While the PC is widely recognized for affecting biodistribution, its role in intracellular trafficking and functional mRNA release remains insufficiently resolved. Here, we conducted a quantitative, comparative analysis of MC3 and SM-102 based spleen targeting SORT LNPs across two distinct serum-derived PC conditions in Jurkat T-cells and HeLa cells. Using live-cell fluorescence microscopy combined with single-particle tracking, we dissected the relative contributions of formulation and PC identity on uptake, trafficking, membrane interactions and functional delivery of mRNA encoding eGFP. SM-102 based particles displayed higher functional delivery across both cell types, yet both formulations displayed strong cell-specific dependencies on serum pre-incubation. Supported Lipid Bilayer (SLB) fusion assays further revealed that both ionizable lipid chemistry and PC composition modulate pH-dependent membrane binding and fusion, with serum presence generally reducing fusion pH responsiveness. Importantly, functional mRNA delivery did not correlate with uptake or accumulation *in vitro* but aligned with intracellular mobility and pH-proximal fusion behaviour. Together, these results further establish the complexity of interactions between PC, SORT LNPs and endosomal membranes, and emphasize the need to rationally design SORT LNPs that leverage cell-specific corona profiles to enhance intracellular delivery.

## INTRODUCTION

Nucleic acid therapeutics has emerged as a new and exciting therapeutic approach for diseases previously deemed incurable by traditional small molecule drugs.^1,2^ With recent advances in delivery vehicles for clinical applications, especially lipid nanoparticles (LNPs), these therapeutics have proven successful in the delivery of small interfering RNA (siRNA) to treat amyloidosis (Alnylam therapeutics) and messenger RNA (mRNA)-based vaccines.^3–6^ mRNA delivery benefits from the nucleic acid protection governed by LNPs and carry promise within a wide range of applications from protein replacement therapy to gene editing and immunology.^7–9^ Despite these promises, classical LNPs administered intravenously accumulate in hepatocytes, significantly limiting the therapeutic scope across tissues, and still face challenges of low endosomal escape.^10–14^

Selective organ targeting (SORT) LNPs have emerged as a simple and promising endogenous targeting platform, by including a fifth lipid component termed a SORT lipid, working as a programmable organ-targeting system.^15,16^ The mechanism behind SORT LNP targeted delivery, has been attributed to the changes in biomolecular identity of the particles by altering the proteins associated on the LNP surface, termed the protein corona (PC).^17–19^ Where classical four-component LNPs have been shown to bind apolipoprotein E (ApoE) in circulation, leading to low-density lipoprotein-receptor mediated uptake in hepatocytes,^10,20^ SORT lipids have shown reduced ApoE binding, driving alternate protein-receptor interactions and effectively shifting cell type and tissue uptake.^15,17^

PC formation is increasingly recognized as a targeting motif and determinant of LNP-cell interactions, however, emerging evidence *in vivo* shows biodistribution and functional delivery are not simply correlated.^21–23^ Specifically, 18:1 1,2-dioleoyl-sn-glycero-3-phospho-L-serine (DOPS) SORT LNPs recently showed significant organ tropism in mice, with functional delivery limited to the spleen, however, biodistribution was found across several organs (Figure 1a).^24^ Further, *in vitro* studies have shown PC to alter cellular uptake, interactions with artificial endosomal membranes,^25,26^ cargo packing^27^ and lysosomal colocalization.^28^ Together these findings suggest PC have a larger impact on functional delivery than previously described, with several bottlenecks – not just cellular uptake, compromising LNP transfection efficiency. However, a systematic, mechanistic understanding of how PC formation on nanocarrier formulations navigate intracellular barriers remains a major bottleneck with compositions, serum protein conditions, cell lines and experimental conditions varying widely between studies, and limiting the comparability and mechanistic insights and information in the rational design of next-generation delivery systems.

**Figure 1.**
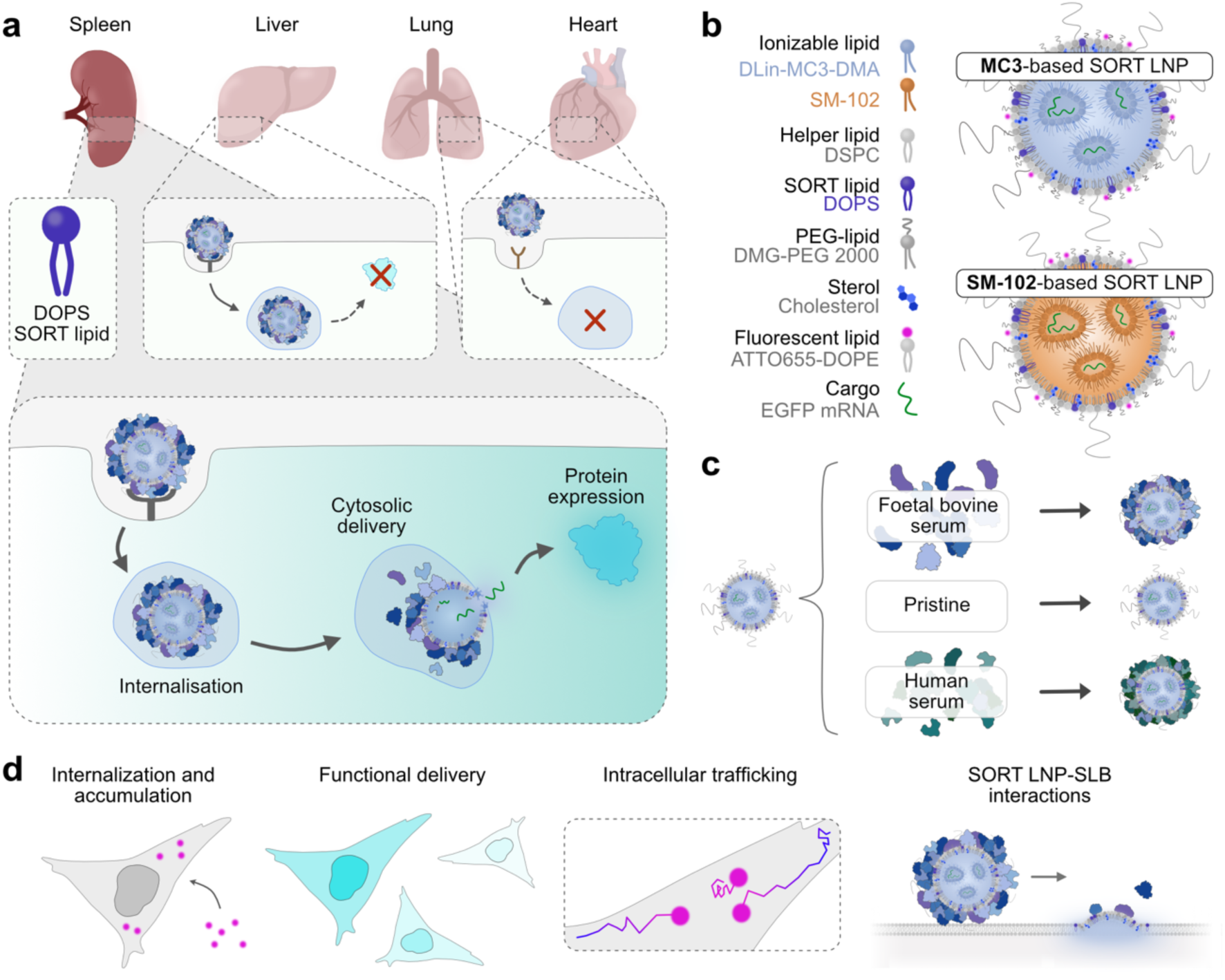
Experimental framework for dissecting protein corona effects on cellular interaction of spleen targeting SORT LNPs, using single-particle live-cell studies. **a**, Schematic representation of *in vivo* delivery of DOPS based SORT LNPs, which have shown functional delivery primarily in the spleen, despite broader biodistribution across organs. b, A schematic representation of the two fluorescently labelled DOPS based SORT LNP formulations investigated in this study. The formulations are identical, varying only in the ionizable lipid; Dlin-MC3-DMA (MC3, blue) or SM-102 (orange), allowing detailed study of their effects. Molar percentages and formulation description are available in Table S1 and Materials and Methods. c, To investigate corona effects, the formulations were pre-incubated in defined serum conditions; foetal bovine serum (FBS) and human serum (HS), forming distinct protein coronas, to be compared to pristine particles. d, Schematic outlining the experimental framework. Our assay probe SORT LNP internalization, accumulation and functional delivery of eGFP encoding mRNA in live cells and investigate dynamic differences between single-particles differing by ionizable lipids and pre-incubated coronas. Further, we probe how these conditions affect interactions with anionic supported lipid bilayers (SLB), under gradual acidification.

In this work, we applied a quantitative and comparative live-cell, single-particle fluorescence microscopy approach, capable of disentangling lipid composition, protein corona formation, and cell-type specific trafficking and how they collectively shape intracellular fate. Investigating 10% DOPS substituted spleen targeting SORT LNPs, we resolve nanoscale trafficking behaviours across cellular systems, enabling direct comparison of two ionizable lipid formulations (see Figure 1b) under distinct serum conditions relative to pristine particles (Figure 1c). By integrating these multivariate insights, our work revealed the intracellular and endosomal interactions that ultimately govern translation between *in vitro* and *in vivo* outcomes. Our findings suggests that increased uptake and intracellular accumulations are decoupled from functional delivery, and the intracellular mobility of SORT LNPs to be a better predictor of functional delivery. Further, the impact of protein corona was found to be highly cell type dependent, highlighting endosomal identity and mobility as a main facilitator for successful endosomal escape. Similarly, we show both ionizable lipid and protein corona can significantly affect interactions with the endosomal membrane, highlighting the need for a better understanding of intracellular mechanistics involved in endosomal escape.

## RESULTS

### T-cell targeting by SORT LNPs reveals significant effects of ionisable lipid chemistry and protein corona on functional delivery of cargo and intracellular accumulation

Inspired by the discrepancy between biodistribution and functional delivery by DOPS SORT LNPs, we formulated two different LNP compositions, varying only the ionizable lipid. We chose two clinically approved ionizable lipids Dlin-MC3-DMA (MC3, Onpattro (patisiran), Alnylam Therapeutics) and SM-102 (Spikevax and mRESVIA/mRNA-1345, Moderna) and formulated the particles with a fluorescently labelled lipid for single-particle studies (Figure 1b, Table S1 and Materials and Methods). Both formulations efficiently encapsulated nucleic-acid cargo: eGFP encoding mRNA, utilized for read-out of functional delivery (sizes and encapsulation efficiencies are reported in Figure S1 and Table S2).

To model in-vitro conditions, we pre-incubated the formulated particles with either 10% foetal bovine serum (FBS), 10% human serum (HS) substituted or serum-free cell media (Figure 1c). Comparing the fluorescence intensity distributions of the serum pre-incubated, pristine and PBS control particles, showed no differences between conditions (Figure 2c, Figure S2), indicating the pre-incubation did not measurably affect the intrinsic size of the formulated particles.^29^

**Figure 2.**
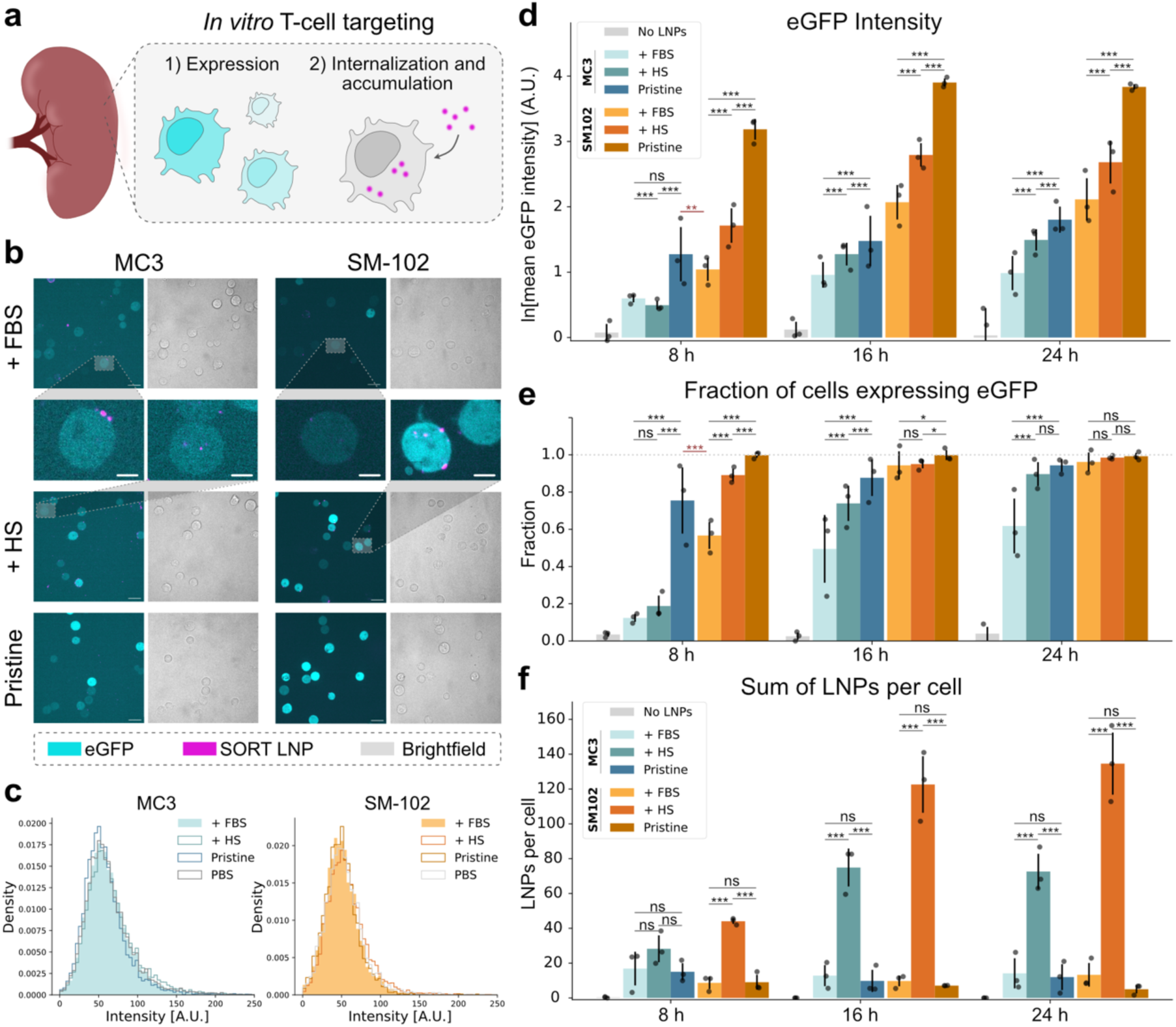
Protein corona significantly effects functional delivery and accumulation of SORT LNPs in Jurkat T-cells. a, Schematic representation of the fluorescence live-cell imaging assay, used to evaluate functional release (eGFP expression), uptake and accumulation of SORT LNPs (LNP detections) in Jurkat T-cells. **b,** Representative live-cell fluorescent 2D SDCM images of Jurkat T-cells 16h after treatment with MC3 based (left column) and SM-102 based (right column) SORT LNPs, under different protein coronas conditions, cyan; eGFP and magenta; Atto655-DOPE lipid on SORT LNP) and brightfield images used to compare the behaviours. Brightness levels are indicated for transparency: 488: 90-120 (MC3), 80-175 (SM-102), 640: 100-150 (all). **c,** Intensity distribution of surface immobilised SORT LNPs shows no detectable differences upon protein corona assembly (left; MC3, + FBS (solid light blue), + HS (blue outline), pristine (dark blue outline). Right; SM-102 + FBS (solid light orange), + HS (orange outline), pristine (brown outline). Both; PBS storage ctrl (grey outline)). Scale bars on zoom-ins are 5 µm. **d-f,** Quantitative comparison of ionizable lipid (MC3; blues and SM-102; oranges) and serum condition effects grouped by timepoints (8h, 16h and 24h) for **d,** Log-transformed and background corrected mean eGFP intensity for eGFP positive cells, **e,** fraction of cells expressing detectable eGFP signals and **f,** Total internalised SORT LNPs per cell. Bars represent means of biological replicates, with each point denoting a biological replicate. Error bars depict standard deviation across biological replicates (N=3). Significance is evaluated by a mixed-effects model, with Bonferroni correction for multiple p-values (see materials and methods) with *pval < 0.05, **pval < 0.005, ***pval < 0.0005 and ns = non-significant. N = 3 biological replicates per condition, with n = ∼45 to 565 cells per condition.

To deconvolve the effects of pre-formed protein corona on SORT LNP-cell interactions, we quantify the functional delivery, evaluated by the eGFP signal produced in transfected cells.^30^ We chose Jurkat T-cells to mimic immune response cells possibly targeted by anionic SORT lipids in spleen tropism^15,16^ and found cells to contain detectable eGFP signals within 8 hours of treatment (Figure 2a and b). Although all conditions showed detectable eGFP expression above non-treated control cells, clear differences in transfection levels were observed between LNP compositions and protein corona conditions (Figure 2d and Figure S3).

The dominant factor in expression levels was found to be SORT LNP composition, where SM-102 based particles consistently produced a higher eGFP signal and more eGFP positive cells compared to MC3 based particles across timepoints (Figure 2d and e). Comparing pristine SORT LNPs after 8 hours of treatment, MC3 particles showed detectable expression in 75.5 ± 17.8% of cells while SM-102 based particles showed 99.8 ± 1.4% eGFP positive cells (Figure 2e). Additionally, SM-102 showed a 6.8 to 11-fold increase in background corrected eGFP intensity in the successfully transfected cells over time (Figure 2d). Markedly however, protein corona showed an additional, significant effect on mRNA expression. For both lipid chemistries pristine SORT LNPs increased the eGFP levels compared to serum coated conditions, with a ∼two-fold difference for MC3 and more than four-fold difference for SM-102 (Figure 2d). Interestingly, a consistent hierarchy emerged across lipid formulations, with pristine SORT LNPs showing improved functional delivery across platforms, followed by HS coating, and lastly showing FBS – the native condition for the cultured cell line, to be the least efficient. The trend follows both in expression level (Figure 2d) and the fraction of eGFP positive cells (Figure 2e) and even suggests that protein corona effects can partially override lipid-dependent advantages (see red significance, 8h timepoint Figure 2d, e).

To assess whether the functional variations in mRNA expression originate form particle accumulation, we quantified intracellular SORT LNP numbers for the protein corona conditions at the investigated timepoints.^29^ The number of internalized particles per cell, was quantified by converting the extracted fluorescence from the intracellular detections to number of particles, based on background corrected single-particle intensity calibration from surface-bound particles SORT LNPs (Figure 2c and Figure S4).^31–33^ Surprisingly, the protein corona showed a profound difference in the intracellular accumulation of particles, with HS protein corona coating exhibiting significantly higher accumulation than the two other remaining conditions, for both SORT LNP formulations (Figure 2f). Interestingly, FBS serum coating and pristine particles showed comparable, low levels of accumulation, despite having the biggest difference in functional delivery.

The increased intracellular particle count did not correspond to improved mRNA expression. Neither can the differences be explained by changes in cell viability, although the proliferation of cells treated with HS pre-incubated particles were increased over non-treated control cells, possibly related to the significant accumulation HS coated particles (Figure S5). Moreover, despite markedly higher functional output, the SM-102 based particles did not consistently exhibit greater accumulation than MC3 (except under HS conditions). These findings indicate that total cellular association or accumulation alone cannot account for the observed differences in transfection efficiency. Together, these results are consistent with literature^17,34^ and suggest that while both lipid chemistry and protein corona composition modulate LNP-cell interactions, the enhanced functional delivery observed for SM-102 and pristine conditions likely arises from differences in intracellular processing rather than uptake efficiency alone. Hence, we next examined early internalization events to study potential differences in early associations.

### Early internalization is minimally affected by protein corona

To assess whether differences in functional delivery arise from altered early uptake, we performed volumetric imaging of Jurkat T-cells by lattice light sheet microscopy, at 15, 30 and 60 min post treatment (Figure 3a,b). Intracellular detections were determined using a previously described in-house method (Schulz F.H, et al, *in preparation*, Tsolakidis K., et al, *in preparation*) for 3D cell segmentation by combining CellPose^35,36^ and SAM 2^37^ (see Figure 3c and methods). In short, the 3D segmentation workflow combines the CellPose based 2D segmentations with SAM 2-assisted z-propagation to generate volumetric cell masks (see Materials and Methods).

**Figure 3.**
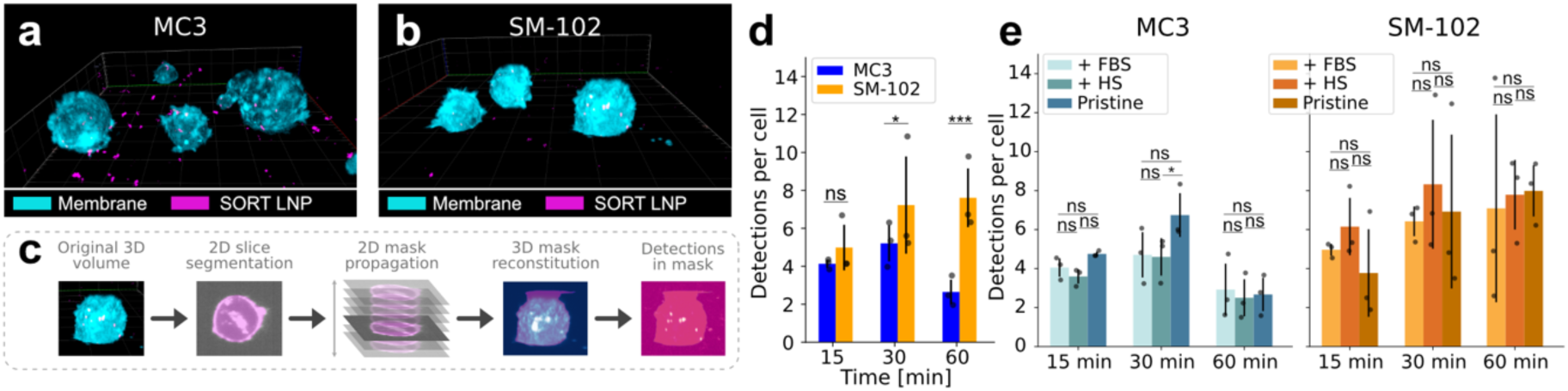
Early internalization in Jurkat cells is minimally affected by protein corona. Representative 3D LLSM volumes of Jurkat cells incubated with **a,** MC3 and **b,** SM-102 SORT LNPs + HS, to capture early internalization events. Cyan = CellMask membrane stain, magenta = ATTO655-DOPE labelled SORT LNPs **c,** Volumetric segmentation workflow. First, a 2D slice of the cell is segmented with CellPose^35,36^, followed by a propagation through all slices using SAM 2^37^. Subsequently the 3D mask is reconstituted and the number of detections per mask is extracted. **d,e,** Mean number of SORT LNP detections per cell. **d,** Comparison of ionizable lipid formulations MC3 (blue) and SM-102 (yellow) following 15-60 min incubation show modest differences at early time points and significant differences following 30 min incubation. Bars represent means of biological replicates, each point denoting a biological replicate. Error bars depict standard deviation across biological replicates. N = 3 biological replicates per condition, with n = ∼30 cells per condition. **e,** Protein corona effects on early internalization for MC3 (right, blues) and SM-102 (left, oranges), grouped by timepoints (15 min, 30 min and 60 min). Bars are means of biological replicates, with each point denoting a biological replicate. Error bars depict standard deviation across biological replicates. N = 3 biological replicates per condition, with ∼10 cells per replicate. **d,e,** Significances are evaluated by a mixed-effects model, with Bonferroni correction for multiple p-values (see materials and methods) with *pval < 0.05, ***pval < 0.0005 and ns = non-significant.

Consistent with previous studies on LNPs comparing MC3 and SM-102 based-LNPs^34,38^, we recorded greater earlier association of SM-102 based SORT LNPs with Jurkat cells, as compared to MC3 SORT LNPs. The small but statistically significant difference at 30 minutes after treatment (Figure 3D), increased to ∼3x fold after 60 minutes incubation for SM-102 as compared to MC3 formulations, likely at least partially driving the differences in functional release observed between compositions in Figure 2d and e. In contrast, our quantitative results showed protein corona composition exerted minimal influence on early uptake (Figure 3e). Generally, protein corona exerted less pronounced effects as compared to the ionizable lipids on early uptake for any of the investigated timepoints, suggesting differences in internalization is inadequate to drive the serum specific differences in functional delivery and SORT LNP accumulation. Importantly, our results emphasize the general need to distinguish early uptake from LNP accumulation over time, which are not perfectly correlated. Thus, while ionizable lipid chemistry affects early SORT LNP-cell association, protein corona identity does not measurably modulate early uptake, but impacts accumulation at later timepoints.

### Protein corona effects are highly cell-type dependent and associated with altered intracellular trafficking dynamics

To evaluate whether the observed formulation- and corona-dependent effects generalize across cellular systems, we performed experiments in HeLa cells (Figure 4a). As in Jurkat T-cells, ionizable lipid was found to be the dominant factor of functional delivery. SM-102-based SORT-LNPs significantly outperformed MC3 formulations, producing more than ten-fold difference in mean eGFP intensity per cell, across timepoints (Figure 4b and Figure S6). In HeLa cells, transfection occurred faster, with all cells showing visible eGFP expression after 8 hours, independent of SORT LNP formulation. Interestingly however, the impact of protein corona composition on functional delivery, differed markedly. While HS-preincubation decreased eGFP expression two-fold compared to pristine MC3 particles, the reduction was substantially smaller (only around 20%) for the SM-102 formulation. Surprisingly, FBS protein assembly on both formulations did not show an inhibitory effect as seen in Jurkat T-cells but retained transfection efficiencies comparable to pristine conditions (Figure 2d and 4b). These results support that protein corona effects on functional delivery are strongly cell-type dependent.

**Figure 4:**
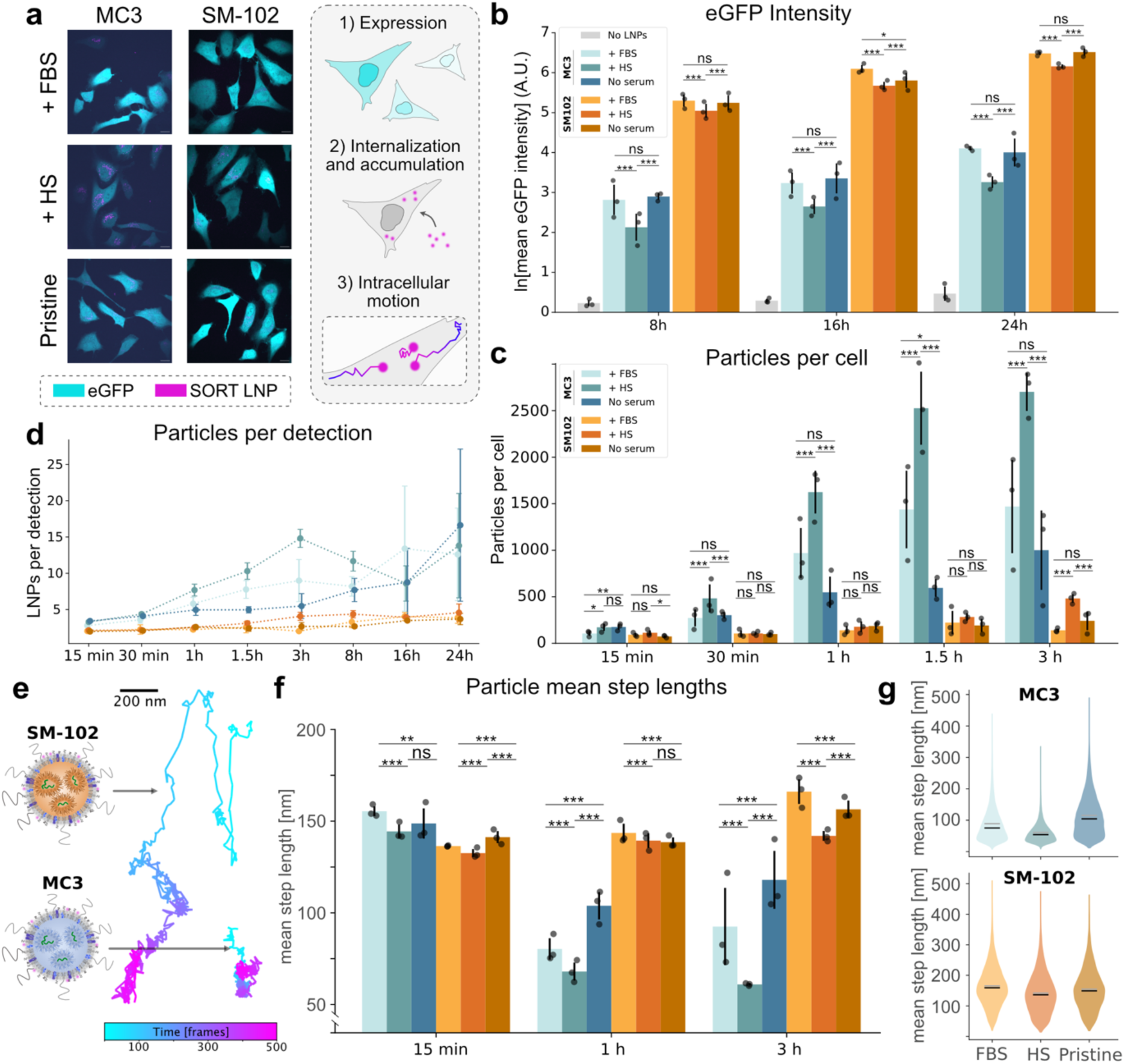
Ionizable lipid chemistry and protein corona composition modulates intracellular trafficking dynamics and functional delivery in HeLa cells. a, Left; Representative live-cell 2 channel fluorescent 2D SDCM images of HeLa cells incubated with MC3 based (left column) and SM-102 based (right column) SORT LNPs for 8h (cyan; eGFP and magenta; ATTO655-DOPE lipid on SORT LNP) at different corona conditions. For clarity brightness levels are 488: 80-210, 640: 100-150 (all). Right; schematic representation of the fluorescence live-cell imaging assay, assessing functional release (eGFP expression), uptake and accumulation (LNP detections) and intracellular movement of SORT LNPs. **b,c,** Quantitative comparison across ionizable lipid (MC3; blues and SM-102; oranges) and serum condition at 8h, 16h and 24h. **b,** Log-transformed and background corrected mean eGFP intensity per cell, and **c,** total number of LNPs per cell. **d,** Temporal evolution of SORT LNPs per detection show increased retention of MC3 based particles in cellular compartments, with + HS particles showing a slight increase in number particles per detection for both lipid formulations, especially between 3h and 8h timepoints. **e,** Representative trajectories displaying diverse intracellular motion of MC3 and SM-102 as indicated. Trajectories are coloured from frame 0 (cyan) to 500 (magenta). Scale bar is 200 nm. **f,** Bars of the mean step lengths for intracellular particles at early internalization timepoints (15 min, 1h and 3h), showing significant effects of both ionizable lipid and protein corona assembly. **g,** Distributions of mean step lengths in violinplots at 3 h timepoint (mean in grey, median in black) for MC3 (from left to right; + FBS, + HS, pristine) and SM-102 (from left to right; + FBS, + HS, pristine). **b,c,f,** Bars are means of biological replicates, with each point denoting a biological replicate. Error bars depict standard deviation across biological replicates, with significance evaluated by a mixed-effects model, with Bonferroni correction for multiple p-values (see materials and methods). *pval<0.05, **pval<0.005, ***pval<0.0005 and ns = non-significant. N = 3 biological replicates per condition, with n = ∼300 to 500 cells per condition.

We subsequently quantified time dependent intracellular uptake and accumulation. The internalization and accumulation of the SORT LNPs show a significant difference between SM-102 and MC3-based formulations after 30 min, but contrarily to previous reported findings in Jurkat T-cells by us and others^34^, we show more MC3-based particles internalizes and accumulates over time in HeLa cells (Figure 4c and S7). The increase is driven by both the number of LNPs per detection (Figure 4d) and the number of detections per area (Figure S8), consistent with enhanced clustering or retention of MC3 particles. SM-102 particles show only a two-fold increase in the number of LNPs per detection from earliest to latest timepoints with around 5 LNPs per detection after 24 hours incubation, whereas the fold-increase is 4.5 for MC3-based particles with 15 particles per detection at the same end-timepoint (Figure 4d, Figure S9). In combination, the decrease in mRNA expression and increased intracellular accumulation further support that accumulation does directly predict functional delivery.

Contrary to lipid effects, protein corona effects on accumulation were modest and temporally dynamic (Figure S7). Comparing early internalization of MC3 SORT LNPs, pre-incubation with HS was seen to significantly increase uptake after 30 min and remained the condition with the highest observed cellular internalization until the 16 h timepoint (Figure 4c and S7). The serum effects are less pronounced for the SM-102 based particles although a small increase in accumulation was found with HS pre-incubation between 3 to 8 h. The increased sum of particles per cell by protein corona was driven by the number of LNPs per detection (Figure 4d) and number of detections (Figure S8) for both lipid compositions. Additional trends in differences were observed between pristine and FBS pre-incubated MC3 particles, however these were non-significant and not observed for SM-102 based particles.

To investigate mechanistic differences in intracellular trafficking between these two formulations and their corresponding serum effects, we analysed particle mobility in intracellular trafficking at early timepoints.^39–44^ Figure 4e shows two representative trajectories of a MC3-based and a SM-102-based particle, both with HS pre-incubation, 3 hours after SORT LNP addition. Qualitatively, the MC3-based particle behaves more confined with smaller steps and less extended in space, as compared to the increased mobility of the SM-102 SORT LNP, in the observation window of 30 seconds. Quantification of the mean step-lengths of all particles revealed significant differences between MC3 and SM-102 SORT LNPs after as little as 30 minutes incubation.^45^ MC3 particles showed progressively reduced mean step lengths to around half the length of SM-102 particles indicating increased confinement and indicative of stagnating in significantly less mobile compartments such as lysosomes (Figure 4f). Interestingly, the SM-102 based particles maintained high mobility across time points consistent with them remaining in active compartments over time.

The single-particle tracking (SPT) further revealed clear protein corona effect on the intracellular trafficking tendencies. HS protein corona decreased the mean step lengths for both formulations, with a more pronounced effect for the MC3-based formulation. Distribution analysis of mean step lengths after 3 hours of incubation (Figure 4g and S10) confirmed this change, with MC3 LNPs showing an increased number of particles with practically immobile particles. In contrast the mean step length distribution for SM-102 is broader and shifted towards higher values, indicating a larger high mobility population. conditions associated with higher functional mRNA delivery (Figures 4b, 4f) consistently displayed greater intracellular mobility, whereas reduced mobility correlated with diminished expression. Taken together these results indicate that both ionizable lipid chemistry and protein corona composition modulates intracellular trafficking dynamics. Further, the results suggests that downstream endosomal processing rather than initial internalization efficiency governs effective mRNA delivery.

### In vitro platform to quantify corona-dependent modulation of pH-triggered membrane fusion efficiency and kinetics

To resolve biophysical insights in our formulations and the role of protein corona during endosomal acidification, we examined SORT LNP interactions with an anionic supported lipid bilayer (SLB) under gradual acidification using time-resolved single-particle TIRF microscopy. The endosome mimicking bilayer (SLB) was made using vesicles with a composition of POPC:POPS:NBD-PE (93.5:6.0:0.5%).^46^ LNPs were pre-incubated with protein conditions, adjusted to the desired pH and added to the SLB with a microfluidic pump system (see Materials and Methods). The approach was repeated 3 times at consecutive pH-drops from physiological pH (7.4) to pH 6.5 and pH 5.5, mimicking early endosome and late endosome conditions respectively.^47^

LNP interactions were quantified by single-particle dynamics and characterized using an in-house supervised machine-learning pipeline combining a convolutional neural network (CNN) and Random Forest classifier to identify and categorize binding and fusion events based on dynamic features including intensity changes, particle morphology, and rupture-associated signatures based on our earlier works (see Materials and Methods).^48,49^ Broadly, the ML-categorisation labelled all SLB-bound trajectories in two overall classes; fusion and non-fusion, subclassified by their duration of interaction with the SLB, and tracking features post-fusion (Figure 5a). While relying on multiple features, a fusion event detection (fusion probability, blue) is generally associated with a distinct drop in intensity (yellow) and increase in the integrated area (green).

**Figure 5:**
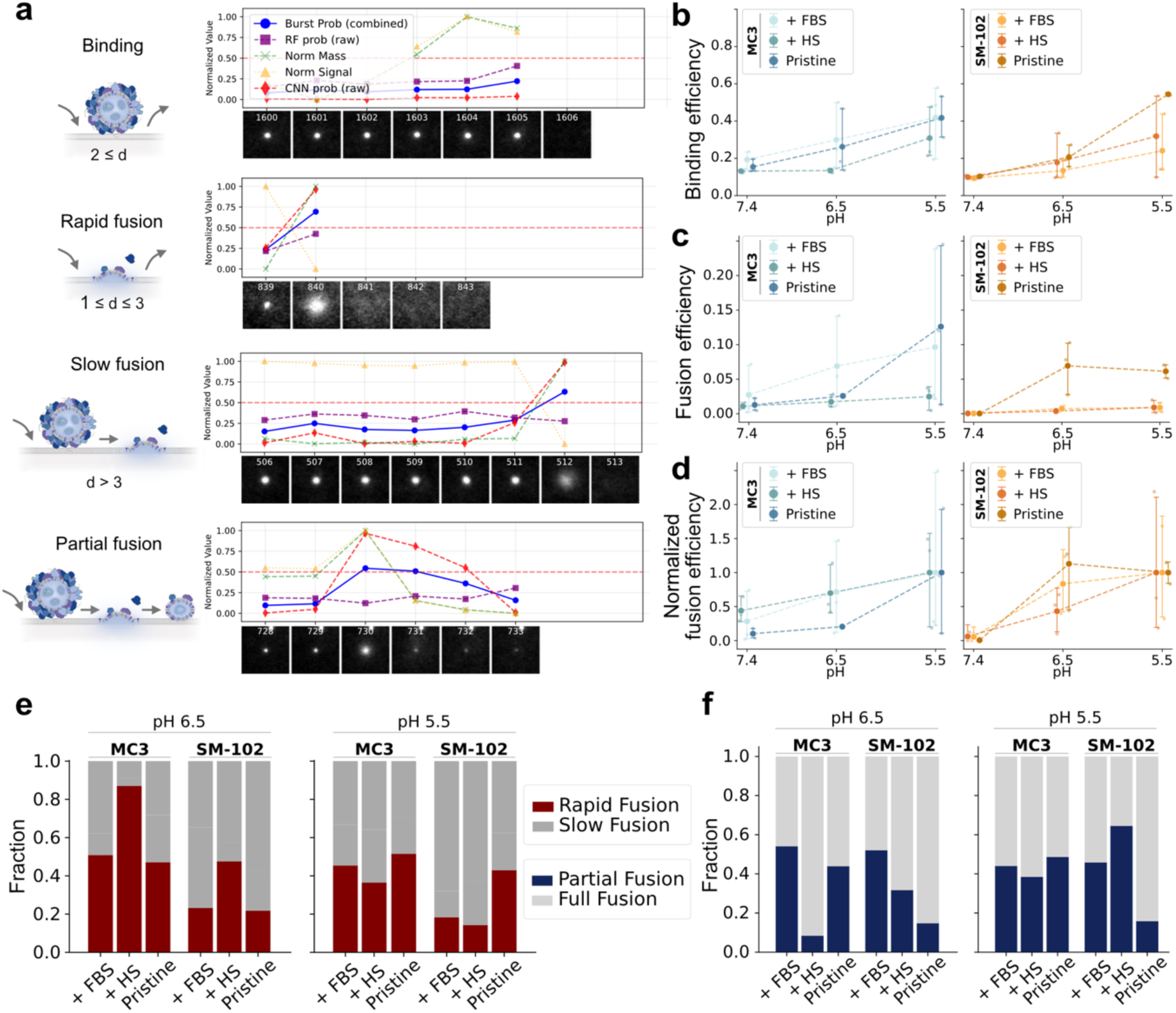
Iionizable lipid chemistry and protein corona composition modulates pH-dependent membrane interactions with supported lipid bilayers. a, Classification examples of binding and fusion events with a supported lipid bilayer. Left, schematic illustrations of binding event, slow fusion, rapid fusion and hemi-fusion respectively. Right, SORT LNP trajectories of binding and fusion events, with the fusion probability (blue) over time, along with selected model inputs; intensity (yellow), normalized mass (green), RF probability (purple) and CNN (red). **b,** Binding efficiency of MC3 (left) and SM-102 (right) based SORT LNPs for the investigated corona protein compositions, across pH conditions (7.5, 6.5, 5.5). **c,** Fusion efficiency, calculated as the fraction of bound particles exhibiting a fusion event, within the experimental time frame, as a function of pH and corona condition for MC3 (blues, left) and SM-102 (oranges, right) based SORT LNPs. **d,** Fusion efficiency, normalized to the fusion at pH 5.5 for all ionizable lipids (left MC3, right SM-102) and serum conditions. **b-d,** Solid points are means of technical replicates, with each faded point denoting a replicate. Error bars depict standard deviation across replicates. N = 3 technical replicates per condition, with n = ∼2.500 to 42.000 particles. **e,** Fraction of fusion events classified as ‘rapid fusion’ (1 ≤ d ≤ 3, red) vs ‘slow fusion’ events (grey). **f,** Fraction of fusion events classified as partial fusion (dark blue) or full fusion (light grey). e-f, Bars are means of technical replicates (N=3).

Binding efficiency, quantified as the number of SLB associated particles per transient detection, increase progressively upon acidification for all conditions, consistent with protonation of the ionizable lipids enhancing electrostatic interactions with the anionic membrane (Figure 5b, Figure S11).^50^ The increase is seen for pristine, HS and FBS preincubated SORT LNPs for both ionizable lipid compositions, suggesting the protonation of ionisable lipids as the primary driver in the interaction.

Similarly, fusion efficiency, quantified as the fraction of SLB-associated particles with a detected fusion event within the experimental time frame, was found to be highly pH dependent (Figure 5c and Figure S12). Generally, fusion increase as pH decrease. Studying the behaviour of pristine SORT LNPs, we find the fusion efficiency increase aligns well with the reported pKa values of the ionizable lipids. Accordingly, pristine MC3 SORT LNPs display increased fusion when the pH is below 6.5 (MC3 pKa 6.44 ^51^) while the increase is observed at pH above 6.5 for pristine SM-102 SORT LNPs (SM-102 pKa 6.68 ^52^), indicating protonation of ionizable lipids are required for membrane fusion. The fusion efficiencies of both lipid formulations are highly comparable, ranging from 2.5% to ∼10% in acidic conditions (pH ≤ 6.5). This efficiency strikingly resembles the reported endosomal escape efficiencies by the community.^11,53–57^ Together with the increased functional delivery of SM-102 based particles (Figure 2de and Figure 4b), our results may indicate efficient escape is likely linked to compartments with a higher pH, early in the endosomal maturation pathway.^57–59^

The protein corona effects on SLB-binding probabilities are neglible but may slightly reduce the pH responsiveness of SORT LNP-SLB fusion (Figure 5a, b). Especially for SM-102 based particles, serum-preincubation (both FBS and HS) shows a significant inhibitory effect on fusion, with serum conditions displaying mean fusion efficiencies below 1% across acidification, while pristine particles reach a mean fusion efficiency of 6.1 ± 0.1% at pH 5.5. Normalizing the fusion efficiency, to the maximum efficiency of each condition, further supports the reduction in pH responsiveness by serum coating (Figure 5d). The rapid increase in fusion is still observed for pristine particles, while serum-preincubation seems to buffer the effect and cause a gradual increase, however, the data exhibits high variability, and conclusions hence should be drawn cautiously.

To further dissect mechanistic differences into the protein corona-dependent fusion behaviour, we quantified fusion kinetics, by measuring the time of LNP-SLB binding to fusion. Fusion events were classified as rapid fusion events if the binding prior to fusion was between 0.5 and 1.5 seconds, or slow fusion if duration > 1.5 seconds (Figure 5a). In Figure 5e, the fraction of rapid versus slow fusion events are shown for the two acidic conditions (pH 6.5 left and pH 5.5 right) where binding and fusion is prevalent. MC3-based particles exhibit a ∼2x higher fraction of rapid fusion events compared to SM-102 based particles, with most fusion events happening within 10 seconds of binding for MC3 and with a wider distribution of fusion times for SM-102 (Figure S13). Acidification had no effect on the fraction of rapid fusion for pristine MC3, the type of corona protein however, had. For MC3 and SM-102, HS pre-incubation resulted in 2x reduction of rapid fusion while FBS had no measurable effect.

In addition to full fusion events, partial or hemi-fusion events were observed, characterized by incomplete rupture and leaving a localized detection post-fusion (see example trajectory in Figure 5a) or even displaying several fusion events during the observed trajectory window. The fraction of partial fusion events exhibited trends inverse to rapid fusion frequency across the pH ranges, with conditions promoting rapid fusion showing fewer partial events (Figure 5f and Figure S14). The fraction of partial fusion events seems comparable between LNP formulations and hence independent on ionizable lipid, but shows serum dependencies which, however, are non-consistent across the investigated pH range.

Collectively, these results, together with the observed effects of protein coronas on mRNA expression, indicate that LNP–PC–SLB interaction and fusion are inherently complex multicomponent processes. Although the SLB system represents a simplified membrane model lacking endosomal curvature and protein machinery, it provides a controlled physicochemical framework for comparing relative fusion propensities across formulations and corona states. Combined with cellular data it supports that corona proteins modulate LNP delivery efficiency at multiple levels, from cell association and uptake, intracellular accumulation, trafficking and interactions with the endosomal membranes. Our findings highlight the interconnected nature of these processes and establish a mechanistic framework for interpreting how protein coronas influence SORT LNP behaviour.

## DISCUSSION

SORT LNPs were developed to control organ tropism by modulating receptor-mediated uptake. However, emerging evidence suggests that PC may further affect downstream intracellular processing.^28^ Here, we present a quantitative, multi-scale analysis of how serum-derived corona composition and ionizable lipid chemistry impact cellular uptake, intracellular trafficking, membrane fusion, and functional mRNA delivery across distinct cell types.

Consistent with previous *in vivo* and *in vitro* findings,^34,38,50^ SM-102 based SORT LNPs exhibited superior functional delivery relative to MC3 formulations in both Jurkat T-cells and HeLa cells (Figures 2 and 4). However, efficiency of both formulations was strongly influenced by pre-incubation with serum proteins. In Jurkat cells, both FBS and HS based PC significantly suppressed functional release, despite comparable early internalization of particles (Figure 3e,f). Interestingly pristine MC3-based particles surpassed SM-102 FBS pre-incubated SORT LNPs on both the proportion of eGFP-expressing cells (Figure 2e) and the eGFP fluorescence intensity among successfully transfected cells (Figure 2d), despite the higher uptake and overall superior efficacy of SM-102 based particles (Figure 3e). In HeLa cells, however, the effect of FBS was comparable to pristine particles. (Figure 4b). Together, our findings indicate that functional delivery is predominantly shaped by ionizable lipids but modulated cell-type dependently by PC assembly, by mechanisms independent on early cellular uptake.

Using SPT, we quantified the intracellular mobility of SORT LNPs at early timepoints in HeLa cells. Our results reveal significant differences in the mean step lengths of internalized particles across timepoints (Figure 4f). MC3 based particles, displayed a decrease in mean step lengths over time, while the SM-102 based particles maintained high displacements, suggesting differences in their intracellular trafficking. Interestingly, the intracellular trafficking was further found to be highly dependent on the pre-incubated PC, highlighting the complexity and the existence of multiple mechanisms determining intracellular delivery. We further found trends of anticorrelation between intracellular mobility (Figure 4f) and PC-dependent particle accumulation (Figure 4c). In HeLa cells, LNPs are well known to accumulate in enlarged EEA1 positive early-like endosomes, associated with increased cellular cytotoxicity and limited endosomal escape.^59^ Previously, this accumulation has been attributed to differences in ionizable lipid composition, yet our data indicate an additional PC dependent mechanism.^59^ The increased mobility of the SORT LNPs correlated with increased functional delivery in HeLa cells (Figure 5b and 5f), suggesting intracellular trafficking in highly mobile intracellular compartments such as early or recycling endosomes, is critical for functional release.^60^

Our results are consistent with previous reports showing uptake and accumulation alone cannot predict LNP functional delivery efficiency.^28,59^ Instead, mRNA delivery increases when the ionizable lipids are protonated at higher pH, with SM-102 achieving the highest functional delivery across cell lines (Figure 2 and 4), again suggesting functional release is linked to endosomes early in the maturation pathway.^57,59^ Although further mechanistic studies are required, this observation aligns well with current hypothesis, that dynamic fusion and fission linked primarily to early or recycling endosomes create membrane imperfections and facilitate endosomal escape.^61,62^

To isolate membrane-level mechanisms, we employed a biophysical anionic SLB system under controlled acidification. As expected, acidification increased membrane binding efficiency of all conditions, consistent with protonation of the ionizable lipids (Figure 5b, S11). The increase was consistent across conditions, suggesting protonation of ionizable lipids is predominantly governing interactions, with limited PC effects. Binding is an important parameter for assessing endosomal interactions, yet the binding efficiency across all conditions was relatively low, remaining close to or below 50% (Figure 5b). Notably, however, binding efficiency is only functionally relevant if it precedes membrane fusion and subsequent release of its mRNA contents.

We found SORT LNP–SLB fusion increase in a pH and ionizable dependent manner for both ionizable lipid compositions (Figure 5c). For SM-102, the fusion efficiency remains negligible around physiological pH but significantly increased for the pristine particles at pH 6.5 where it plateaued ∼7% with further acidification, aligning with endosomal estimates from *in vitro* studies.^53,54,57,59^ In stark contrast, serum proteins substantially suppressed fusion in both serum conditions, reducing efficiency to ∼1% (Figure 5c and Figure S12). Despite the large variation in the data, the ionizable lipid component appear dominant for pH dependent fusion, PC modulate the effect by decreasing pH responsiveness. The same trend appeared for differences in fusion kinetics, where MC3-based particles showed faster time from binding to fusion (Figure 5e and Figure S13). Further, we observe PC-dependent differences in the fraction of partial fusion events, which exhibit trends inverse to rapid fusion, and further independent of ionizable lipids (Figure 5f). Currently, the correlation between partial fusion events and functional delivery is unknown but may attribute to the differences observed in PC-dependent functional delivery. We speculate the underlaying cause of PC modulation may be attributed to steric or electrostatic PC-SLB interactions or arise from internal structural reorganization of the particles upon PC binding.^26,27,46^

By integrating live-cell single-particle tracking with a controlled biophysical membrane assay, we establish a mechanistic framework linking protein corona composition, cellular uptake, intracellular trafficking behaviour and fusion competence to functional mRNA release. Our combined results show, that while ionizable lipid composition is predominantly governing cellular effects, these are highly modulated by PC in a cell-type dependent manner. These effects could explain discrepancies between biodistribution and functional release and indicate SORT LNP engineering should extend beyond receptor targeting and integrate PC considerations to a higher extend, for both extracellular and intracellular targeting. We highlight the importance of high mobility intracellular trafficking, and encourage future studies expand on PC-LNP interactions, and how they govern intracellular decision points and facilitate functional release. Understanding these cellular complexities, may be the key missing element for improving functional nucleic acid therapeutic delivery.

## RESOURCE AVAILABILITY

Raw and processed data along with all original code and code used for analysis will be made publicly available on ERDA and GitHub upon publication.

## ACKNOWLEDGEMENTS

We thank the members of our laboratories and Center for Optimized Oligo Escape and Control of Disease (COE) for encouragement and valuable discussions. We further extend our gratitude to professor Nie Guangjun and his lab at the University of Chinese Academy of sciences, for sharing their SORT DOPS lipid composition and insights on *in vivo* biodistribution for this paper. This work was funded by the Villum Foundation (grant 18333 and 40801), The Novo Nordisk Foundation Challenge Center for Optimised Oligo Escape and Control of Disease (NNF23OC0081287), and The Center for 4D Cellular Dynamics (NNF22OC0075851). N.S.H. is affiliated with the Novo Nordisk Foundation Center for Protein Research (CPR) funded by a generous donation from the Novo Nordisk Foundation (grant NNF14CC0001). S.V.B. was supported by the Sino-Danish Center for Education and Research (SDC).

## AUTHOR CONTRIBUTIONS

S.V.B. and N.S.H. wrote the manuscript with input from all authors. S.V.B performed experimental design with inputs from N.S.H, LNP formulation, sample preparation, cell culturing, viability studies, live-cell fluorescence imaging, and SPT in Jurkat and HeLa cells, along with the associated analysis and statistical testing. S.V.B. performed all 2D cell segmentations, and K.T. developed and performed 3D cell segmentations. S.V.B. and G.K. carried out SLB fusion experimental design, with G.K. performing the SLB preparation and TIRF measurements. M.W.D. performed SPT on the TIRF data and developed and evaluated the machine-learning-based SLB fusion analysis framework. S.V.B, M.W.D., and N.S.H. performed data interpretations. N.S.H. and S.V.B. designed the project. N.S.H. had the overall project management and project supervision.

## MATERIALS AND METHODS

### Materials

DSPC, 18:1 PS (DOPS), DMG-PEG2000, Cholesterol, 1-palmitoyl-2-oleoyl-sn-glycero-3-phosphocholine (16:0-18:1 PC; POPC; 850457C), 1-palmitoyl-2-oleoyl-sn-glycero-3-phospho-L-serine (16:0-18:1 PS; POPS; 840034P), 1,2-dioleoyl-sn-glycero-3-phosphoethanolamine-N-(7-nitro-2-1,3-benzoxadiazol-4-yl) (18:1 NBD-PE; 810145C), SM-102 and MC3 lipids were purchased from Avanti Polar Lipids Inc. ATTO655-DOPE was purchased from ATTO-TEC (Siegen, Germany). CleanCap® EGFP mRNA (5 moU) was purchased from TriLink BioTechnologies. Microscopy slides were obtained from Ibidi, while Citrate buffer (pH 4) and DEPC-treated water were purchased from Invitrogen^TM^. Triton X-100, anhydrous Tetrahydrofuran >99.9%, fibronectin from human plasma, Human serum (source SLCQ2793), Foetal bovine serum (FBS, lot no. 0001689456), DMEM, DMEM without phenol red, DPBS, PBS, Quant-it^TM^ RiboGreen assay and CellMask Green plasma membrane stain were purchased from Sigma-Aldrich Denmark. RPMI1640, RPMI 1640 without phenol red and Ethanol 99%+ was purchased from Fisher Scientific^TM^. CellTiter 96® MTS PMS assay was purchased from Promega.

#### Experimental

### SORT LNP formulation

SORT LNPs were assembled by microfluidic mixing on a custom system (Harvard Application Pump33 DDS) fitted with a herringbone mixer glass chip (Darwin Microfluidics). The flow ratio was 3:1 (aqueous:ethanol) with a total flow rate of 500 µL/min. DOPS was reconstituted in THF, while all remaining lipids were reconstituted in 99%+ ethanol and mixed in molar ratios: 50:10:38.3/1.5/0.2 Ionizable lipid/DSPC/Cholesterol/DMG-PEG2000/ATTO655-DOPE w. 10% wt/wt DOPS vs total lipids, with either MC3 or SM-102 as the ionizable lipid constituent^63^ (see effective molar ratios in Table *S1*). The mRNA cargo (CleanCap® eGFP mRNA, fully 5moU substituted) was suspended in 10 mM RNase-free citrate buffer at pH 4.0 immediately before LNP assembly, in a 1:40 wt/wt (mRNA:lipids) ratio. Following formulation, ethanol was removed by diluting the sample in cold 1xPBS to a total volume of 4 mL in a 10kDa MWCO Amicon® Ultra centrifugal filter (Milipore) and diafiltrated with centrifugation at 3000 x g 4°C. The dilution and diafiltration was performed twice, followed by sample storage at 4°C. SORT LNP size and polydispersity was characterized by dynamic light scattering (Malvern Panalytical Zetaseizer), accounting for ATTO655 fluorescence with a red fluorescence filter. mRNA encapsulation and total mRNA concentration of the formulated LNPs was determined with a commercially available encapsulation efficiency assay (Quant-it^TM^ RiboGreen RNA Assay Kit, Invitrogen). Following the low-range protocol from the manufacturer, the amount of unencapsulated mRNA from intact SORT LNPs were compared to the total mRNA of disrupted SORT LNPS (pre-incubation with 0.1% v/v Triton X-100) and measured by fluorescence on a plate reader (Molecular Devices, SpectraMax iD3). Total encapsulated mRNA was used to dose LNPs throughout.

### Supported Lipid Bilayer

Negatively charged supported lipid bilayers (SLBs) were formed using synthetic lipid vesicles prepared by lipid film hydration followed by freeze-thaw cycling and extrusion.^64^ Lipids were mixed at molar ratios of 93.5:6.0:0.5 (POPC:POPS:NBD-PE). The lipid mixture was dried under a gentle nitrogen stream and placed under vacuum overnight to remove residual solvent.^25^ The resulting lipid film was rehydrated in 1x PBS for 1 h to a total lipid concentration of 2 mg/mL. To promote the formation of unilamellar vesicles, the suspension was subjected to ten freeze-thaw cycles consisting of 1 min at -78 °C followed by 1.5 min at 40 °C. Vesicles were subsequently extruded 21 times through polycarbonate Track-Etch membranes with pore diameters of 50 nm and 30 nm (Whatman Nuclepore, Cytiva, Marlborough, MA, USA) using a mini-extruder (Avanti Polar Lipids, Alabaster, AL, USA). Vesicle suspensions were stored at 4 °C and used for SLB formation. Microfluidic chambers were assembled using plasma-cleaned glass substrates and adhesive flow chambers (Ibidi sticky-Slide VI 0.4). Glass slides were sequentially cleaned by immersion in an ethanol-NaOH solution (5:1, v/v) for 10 min, thoroughly rinsed with ultrapure water, dried under nitrogen, and plasma treated for 5 min. Following a second rinse and drying step, the substrates were subjected to an additional 5 min plasma treatment immediately prior to assembly of the microfluidic chamber. Supported lipid bilayers were formed by diluting vesicles in PBS to a lipid concentration of 200 μg/mL and injecting 60 μL of the suspension into the chamber, resulting in spontaneous vesicle rupture and bilayer formation on the glass surface.^25^ Following bilayer formation, the chamber was flushed with 1x PBS (0.3 mL at 100 μL/min) to remove excess vesicles and subsequently exchanged into citrate-phosphate buffer (pH 7.4; 0.1 mL at 100 μL/min). All washing steps were performed using a peristaltic pump (LabV1, Shenzhen, China).

### Cell culture

Jurkat cells were obtained from Cytion (CLS Cell Line Service GmbH, ref 302147) and cultured in RPMI1640 with 10% heat-inactivated foetal bovine serum (FBS) at 37°C and 5% CO2. HeLa cells were obtained from ATCC (CCL-2) and cultured in DMEM supplemented with 10% heat-inactivated FBS, at 37°C and 5% CO2. Experiments were performed on Jurkat cells between split level #6 – 21, and HeLa cells between #6 – 19.

### Sample preparation and LNP serum protein incubation

Generally, HeLa cells were seeded 1 day prior to LNP treatment in ibidi IbiTreat 8-well μ-slides for SDCM experiments. Cells where incubated at 37°C, 5% CO2 and 70% humidity until treatment. An hour prior to treatment, the cell media was exchanged to serum-free DMEM. Jurkat T-cells were seeded on the day of LNP addition in ibidi IbiTreat 8-well μ-slides for SDCM experiments or ibidi glass-bottom 8-well μ-slides for LLSM experiments. To increase Jurkat cell adhesion, microscopy slides where treated with 11 μg/mL human fibronectin in DPBS for 1 hour at room temperature, followed by 3x washing with DPBS. Cells were added in RPMI1640 without serum and left to settle 60 minutes prior to treatment. SORT LNPs were pre-incubated with serum proteins to form the protein corona. Mimicking in-vitro conditions, the particles (mRNA concentration 10 ng/ μL) were mixed 2:1 v/v in media containing either 10% foetal bovine serum (FBS), 10% human serum (HS), or without serum at 4°C for 30 minutes immediately before addition to cells or for use in single-particle microscopy. For all cell experiments, SORT LNPs were dosed at 240 ng/mL mRNA.

### Single particle characterization and Live cell SDCM

Single LNP characterization, eGFP expression from encapsulated mRNA, LNP accumulation (Jurkat and HeLa cells) and early internalization (HeLa) experiments were performed using an inverted Spinning Disk Confocal Microscope (SDCM) (Olympus SpinSR10) equipped with an oil immersion 60X objective (Olympus) with a numerical aperture of 1.4 and a CMOS camera (photometrics PRIME 95B) with an effective pixel size of 183 x 183 nm. The EM gain was set to 2 for all experiments.

#### 1. Single SORT LNP characterization on SDCM

Protein corona was assembled as previously described, including a control dilution in 1x PBS. LNPs were diluted 1:2000 in imaging media and left to settle for 30 minutes at 37°C, 5% CO2 in the corresponding wells of an ibidi IbiTreat 8-well μ-slide. Just prior to imaging, the wells were washed 1x in imaging media. 10 fields of view (FOV) were acquired by exciting ATTO655-DOPE with a 640 nm laser at 15% laser power and 50,04 ms exposure. Similarly, 10 FOV were acquired with a laser power of 25% with the remaining settings constant.

#### 2. Live cell eGFP expression and particle accumulation on SDCM

10.000 HeLa cells/well or 20.000 Jurkat cells/well were seeded in microscopy slides and treated with SORT LNPs as previously described. After 8 hours, 16 hours or 24 hours of incubation respectively, cells were washed 1x with imaging media (DMEM without phenol red for HeLa cells or RPMI1640 without phenol red for Jurkat cells) and imaged with SDCM. The contour of the cells was imaging with a LED brightfield illumination lamp, EGFP was excited by a 488 nm laser at 25% laser power while ATTO655-DOPE was excited by a 650 laser at 15% laser power. Imaging was performed sequentially with 50.04 ms exposure time per image, in 1 technical replicate with 10 FOV per condition. EGFP expression and SORT LNP accumulation were performed in 3 biological replicates.

#### 3. Live cell early internalization of SORT LNPs on SDCM

5.000 HeLa cells/well were seeded in microscopy slides and medium was replaced with serum-free DMEM prior to treatment, as previously described. Cells were stained for 5 minutes with CellMask green (1:1000), washed 1x in imaging media, followed by SORT LNP treatment. LNPs were not removed from solution and continuous uptake was allowed over the timeseries. CellMask green was excited using a 488 nm laser at 5% laser power and 50.04 ms exposure time, while ATTO655-DOPE was excited using a 640 laser at 25% laser power and 50.04 ms exposure time for 500 frames, with a final frame rate of 51 ms. 1 technical replicate with 3 FOV were acquired per condition per timepoint (15 minutes, 30 minutes, 60 minutes, 90 minutes and 180 minutes) in 3 biological replicates.

### Live cell LLSM (internalization)

Early internalization timepoints in Jurkat cells, were performed on a ZEISS Lattice Lightsheet 7, equipped with two Hamamatsu ORCA-FusionBT CMOS cameras, 44.83x (NA 0.4) and 13.3x (NA 1.0) water-based objectives (detection and illumination respectively, ZEISS). Data was acquired using the 30×1000 μm light sheet. The light sheet was aligned before all measurements, by casting 0.1 μm TetraSpeck^TM^ Microspheres in high gel agarose (1:100) in an empty well on the sample microscopy slide and adjusting settings to optimize the point spread function (PSF) of the beads. Voxel size 0.145×0.145×0.145 µm.

Jurkat cells were seeded as previously described (20.000 cells/well), stained for 5 minutes with CellMask green (1:1000), washed 1x in imaging media, followed by SORT LNP treatment as previously described. CellMask green was excited using a 488 nm laser at 1% laser power and 5.0 ms exposure time, while ATTO655 was excited using a 640 laser at 3% laser power and 5.0 ms exposure time, sampled at 200 nm slices for 315 slices per field of view, for 25 frames. Each timepoint (15 minutes, 30 minutes and 60 minutes) was recorded in 1 technical replicate containing 3 fields of view, in 3 biological replicates.

### Single-particle fusion TIRF

Single-particle fluorescence experiments were performed using an inverted total internal reflection fluorescence (TIRF) microscope (IX83, Olympus) equipped with a 100x oil-immersion objective lens (UAPON 100XOTIRF, NA 1.49), an EMCCD camera (ImagEM X2, Hamamatsu), and a quad-band emission filter cube for efficient rejection of excitation light. The penetration depth of the evanescent field was set to 100 nm. Image acquisition was performed with an EM gain of 300, a pixel resolution of 512 x 512 pixels in 16-bit grayscale, and a field of view corresponding to 81.92 μm². All experiments were conducted at room temperature. Fluorescence excitation was provided by solid-state lasers (Olympus) exciting NBD-PE at 488 nm and Atto655-labeled LNPs (Atto655-DOPE) at 640 nm.

For LNP-membrane interaction assays, LNPs were preincubated with serum, as previously described, by mixing 10 μL of LNP suspension with 5 μL DMEM with 10% serum and incubating for 30 min at 4°C. Prior to injection, all LNP samples were diluted in citrate-phosphate buffer (1:135) adjusted to the desired pH and incubated for 5 min to ensure protonation of ionizable lipids. Experiments were performed at pH 7.4, 6.4, or 5.6. LNP suspensions (100 μL per injection) were introduced into the microfluidic chamber using a peristaltic pump (LabV1, Shenzhen, China) at a constant flow rate of 100 μL/min. Time-lapse movies were acquired at 12% laser-power (640 nm) and 50 ms exposure time at 2 frames per second for 15 and 20 min per condition (SM-102 and MC3 respectively), with two fields of view recorded sequentially per experiment. Subsequently the pH was adjusted by addition of new pre-incubated SORT LNPs at the desired pH, and the same FOVs where continuously imaged. For each experimental condition, three independent technical replicates were performed.

### MTS PMS viability

Following the protocol from the manufacturer, cell proliferation was examined with MTS PMS at max exposure (24h) to SORT LNPs in the different serum conditions. In short, cells were seeded similarly to the expression experiments with 3.300 HeLa or 6.600 Jurkat T-cells per well in a 96-well plate. The cells were treated with 240 ng/mL mRNA in SORT LNPs at different protein corona conditions 24h prior to viability assessment. MTS-PMS was mixed 20:1 immediately before experiments and 20μL mix was added to the cells. The plate was incubated at 37°C under shaking (5 rpm) protected from light for 2h for HeLa or 5h for Jurkat T-cell, after which absorbance was measured at 492 nm and 690 nm on a plate reader (Molecular Devices, SpectraMax iD3). Viability was calculated as the difference in the background corrected (MTS-PMS no cells) absorbance divided by the absorbance of the non-treated cells.

### Analytical

#### 2D cell segmentation

Cell segmentation of both cell types was performed using Cellpose v3.0.10.^36^

Jurkat cells were segmented using both the bright field (BF) and eGFP channels with the standard Cyto3 model. For conditions with low eGFP expression (ctrl cells, MC3 + FBS and MC3 + HS for all timepoints), we performed an amplification of the signal prior to segmentation. A gaussian filter was applied, pixel values where amplified to the power of seven, normalized to the maximum intensity of the image, and subsequently used only to extract segmentation masks. For all segmentations the parameters were diameter 75 µm, flow_threshold 0.4 and cellprob_threshold 0. HeLa cells were segmented by 2 different in-house Cellpose models, on experimental training data Expression data was segmented by their eGFP signal, and internalization data by the stained cell membrane. Following the author guidelines for both data sets, we initiated training with the build-in Cyto3 model. Subsequently, we inspected and corrected the masks before updating the model and continue the process on additional data until good performance was reached. Subsequently the experimental data was segmented using the customized models with settings flow_threshold 0.4, cellprob_threshold 0 and the diameter from the training set. Both models are available as per the data and code availability statement.

#### 3D cell segmentation

Volumetric segmentation of Jurkat cells obtained from LLSM-imaging, was performed using a previously described, in-house hybrid approach, combining Cellpose3 and the Segment Anything Model 2 (SAM 2).^35,37^ (Schulz F.H, et al, *in preparation*, Tsolakidis K., et al, *in preparation)* Firstly, single 2D slices were obtained from the original 3D LLSM datafiles, approximately in the middle of the cells (slice = 30) and segmented from the membrane signal using the standard Cyto3 Cellpose model. Subsequently, the 2D video segmentation capabilities of SAM 2 were adapted to propagate 2D segmentations across z-stacks, effectively treating sequential z-slices as frames. Segmentation was performed across the full z-stack, by splitting the data into substacks around the reference slice. SAM 2 was used to propagate the segmentation sequentially and bidirectionally through both substacks, using the centroid of the previous masks as initial prompts. Finally, the substacks were merged to create the final 3D cell segmentations.

#### eGFP intensity extraction

The eGFP intensity of individual cells, was calculated as the numerical average of the raw pixel values within the associated masks from the segmentations. Subsequently, the intensities were background corrected by subtracting the mean background fluorescence of the background (100 A.U.) and log-transformed for visualization and statistical testing.

### Quantification of LNP internalization and accumulation (SDCM)

#### 1. Particle detection in 2D

Atto655-labelled SORT LNPs were detected using an in-house tracking script based on a GPU-accelerated Crocker-Grier algorithm^65^, for sub-pixel localizations of point spread functions (PSFs) in 2D, based on the Crocker-Grier algorithm with settings; object diameter 7, separation 3, minimum mass 10, SNR = 0.1, max_iterations = 10, shift_threshold = 0.6 and noise_size = 1. A doughnut correction was performed to background correct the intensities of particles based on local background variations, and saved along with particle position (x,y) related raw and integrated intensity measures. The settings were kept constant for detection in all SDCM experiments across timepoints and cell lines.

#### 2. Number of LNPs per detection

To determine the mean number of SORT LNPs per detection, we extracted all corrected integrated intensities for each detection within the extracted cell masks, per condition, per biological replicate. We defined the base gaussian function of the surface-bound particles with the mean (μ_0_) and standard deviation (σ_0_) of the normal distribution (Figure S2) obtained at the corresponding imaging conditions.

Subsequently, we modelled the one-dimension intensity distribution of the corrected intracellular detections using a Gaussian Mixture Model (GMM), in a physically constrained scaling law where the means and standard deviations are fixed by the base gaussian function

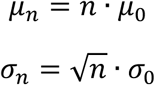

Where *n* denotes the number of particles contributing to the detection. The model was fitted within the observed intensity range. Candidate component numbers were first estimated on a coarse grid and filtered by support overlap with the data. Mixture weights were estimated using a fully vectorized Expectation–Maximization (EM) algorithm with fixed component means and variances as a described above. The fit was iteratively refined to a finer *n* resolution using a coarse-to-fine multigrid strategy. To safeguard the EM fitting and obtain the minimal number of physically meaningful components, numerical floors were applied to the PDF and mixture weights, enforcing a minimum weight of 1×10^-12^. Further, a ℓ_1_ penalty was applied to the mixture weights to suppress components with negligible support. Model quality was assessed using the Bayesian Information Criterion (BIC), counting only mixture weights as free parameters.

The final model outputs the weights and components of the final fit. Components were subsequently sorted by weight and the effective weighted *n* was computed to account for 99.99% of the cumulative mixture weight, which was used as the quantitative measure of the number of particles per detection (see Figure S9). The fit was performed per biological replicate.

#### 3. Number of LNPs per cell

The number of SORT LNPs per cell, was calculated with a single detection approach and aggregated per cell. Specifically, the doughnut corrected integrated intensity of each detection, was divided by the numerical mean of the single-LNP detections for the corresponding imaging settings and summarized per cell mask.

#### 4. Single-particle tracking and mean step length analysis

For dynamic analysis of SORT LNP internalization in HeLa cells, particles were detected across frames (Crocker-Grier based algorithm as described above with object diameter 7, separation 3, minimum mass 20, SNR 0.2 and max iterations 10) and linked into trajectories using a nearest-neighbour association scheme based on spatial proximity. A maximum search radius of 9 pixels was employed with 3 frames memory. For each unique particle ID, the displacement was calculated by the Euclidean distance between locations in consecutive frames and followingly averaged to obtain the mean step length per particle. To exclude extracellular trajectories or spurious particles, only particles with a trajectory length > 50 frames were included in the analysis. Mean step-length were followingly converted from pixels to nm using the effective pixel size (183 x 183 nm).

### LNP internalization (LLSM)

Atto655-labelled SORT LNPs were detected using an in-house tracking script, for sub-pixel localizations of PSFs in 3D. Based on the Crocker-Grier algorithm^65^, the particles were detected using the following tracking parameters: object diameter 7 (in all dimensions), SNR = 1.8, max_iterations = 10, shift_threshold = 0.6 and noise_size = 1 (in all dimensions). Using the 3D segmented masks, we extracted the number of detections within the x,y,z positions of the cells, effectively excluding surface bound and extracellular particles.

### Quantitative Image Analysis of LNP fusion with SLB

Lipid nanoparticle (LNP) disruption events were detected by monitoring single-particle dynamics following interaction with a supported membrane layer. Fusion events were identified by their single particle trajectorial features, e.g. particle intensity, size, and morphology changing throughout time, consistent with particle rupture, as well as a convolutional neural network (CNN) trained to classify ROIs in a temporal context.

### Image Processing and Single-Particle Tracking of LNP fusion

#### 1. Illumination correction

To correct for spatially nonuniform illumination and slow temporal background fluctuations, arising e.g. from successive fusions in the FOV, a custom flat-field correction procedure was applied to all image sequences.

First, the background intensity in each frame was modelled as a two-dimensional, axis-aligned Gaussian function with an additive offset. To reduce computational cost while preserving temporal trends, background estimation was performed on every 50th frame. Prior to fitting, sampled frames were strongly blurred using a Gaussian filter (*σ* = 90 pixels) to suppress high-frequency features arising from particles and noise, yielding a more robust optimization for accurate illumination profile parameters.

The Gaussian parameters (amplitude, center position, spatial spread in both axes, and offset) obtained from these fits were interpolated across all frames using cubic splines, with linear interpolation as a fallback when necessary. This yielded a smoothly varying, time-resolved background model for the entire acquisition. Each frame was then normalized by dividing by the reconstructed background and scaling by the median background intensity, effectively flattening the illumination profile. As particles fusion, they contribute to the signal of the local background, which hence increases in intensity over time. Therefore, it was critical that we assess the illumination profile dynamically.

#### 2. Particle detection and tracking

Single-particle trajectories were extracted using a Laplacian-of-Gaussian (LoG) blob detection approach. A broad range of LoG filter scales was used to detect particles with apparent radii between 2 and 20 pixels. This wide detection window was essential for capturing fusion events, during which particles can transiently expand or diffuse, resulting in an increased apparent size.

Detected particles were linked across frames into trajectories using a nearest-neighbour association scheme based on spatial proximity. A maximum search radius of 15 pixels was employed, and detections below a signal-to-noise ratio threshold of 1.8 were excluded to suppress spurious tracks. The SPT yields a set of related descriptive tracking features for use in further assessment.

### Fusion Detection Model

#### 1. Classification framework

Fusion events were identified using a supervised machine learning framework operating at the single-frame level while considering a local temporal context. For each tracked particle frame, the model outputs a fusion probability (*p*_fusion_) representing the likelihood that the particle undergoes a fusion event at that time point. The final classifier is an ensemble composed of two complementary branches: (i) a Random Forest (RF) classifier operating on SPT features with short-range temporal context (t+1, t, and t-1 features), and (ii) a lightweight 3-channel (on the same temporal context) CNN operating directly on image patches centered on each particle. This hybrid design enables the model to integrate quantitative trajectory descriptors with local image-level information.

#### 2. Model configuration

The Random Forest classifier consisted of 100 decision trees with a maximum depth of 10. We employed bootstrapped aggregation and out-of-bag (OOB) evaluation to improve robustness and mitigate overfitting. Missing values in the single-particle feature set were handled using median imputation. In parallel, a lightweight CNN was trained to classify fusion events based on raw image content. For each particle frame *i*, a 20×20 pixel crop centered on the particle coordinate was extracted from three consecutive movie frames *i*-1, *i*, *i*+1, forming a three-channel input tensor. At movie boundaries, frames were clamped to valid indices. Each sample was normalized by subtracting its mean and dividing by its standard deviation. The CNN architecture is small by design and comprised two convolutional layers (3 → 8 and 8 → 16 channels) with ReLU activations and pooling, followed by global average pooling and a linear output layer producing a single logit, which was converted to a probability using a sigmoid activation.

The final fusion probability was computed as a weighted (default was equal contribution) combination of the RF and CNN outputs:

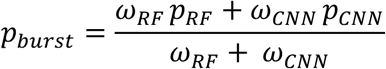

If one branch was unavailable (e.g., CNN disabled), the ensemble reduced to the available classifier.

#### 3. Feature set

The Random Forest branch operated on a set of eight quantitative features derived from the SPT analysis, capturing particle intensity, size, shape, and trajectory context (Table S3). In addition to per-frame measurements, short-range temporal context was incorporated by augmenting the feature vector with values from the immediately preceding and following frames within the same trajectory. Specifically, temporally shifted (frame *i*-1) and (frame *i*+1) versions of the mass, signal intensity, eccentricity, and particle radii were included. At track boundaries where temporal neighbours were undefined, the corresponding context features were set to zero.

#### 4. Model training and evaluation

The ensemble fusion detection model, combining the Random Forest and CNN branches, was trained offline on a labelled dataset comprising 2457 frames and evaluated on a held-out test split of 615 frames. All reported performance metrics for the ensemble correspond to the final classifier after probability fusion of the RF and CNN outputs. Model performance was assessed using standard classification metrics, including accuracy, F1 score, precision, recall, and log-loss (see Table S4).

The RF-only ablation exhibits markedly reduced performance relative to the ensemble, demonstrating that the inclusion of temporal context features and image-based CNN information is critical for reliable fusion detection.

#### 5. Human-in-the-loop training

Model training followed a human-in-the-loop strategy to iteratively refine classification performance on experimental data. Candidate frames were selected for manual annotation using a combination of uncertainty-based sampling, confidence-based sampling, and uniform random sampling to balance boundary refinement with coverage of the full data distribution.

For annotation, each candidate frame was presented within a short temporal window centered on the frame of interest, allowing human annotators to assess dynamic context. Labelled frames were incorporated into the training set, and the classifier was retrained iteratively as new annotations became available.

### Fusion Event Definition and Post-Processing

Frame-wise fusion probabilities produced by the classifier were converted into discrete fusion events using temporal post-processing. Frames with predicted fusion probability ≥ 0.5 were classified as fusion frames.

To distinguish prolonged fusions from multiple independent fusion events within the same trajectory, consecutive fusion segments were merged unless separated by at least five consecutive non-fusion frames. Gaps shorter than this threshold were bridged, yielding a single continuous fusion event.

### Track Classification

Particle trajectories were classified into distinct behavioural types based on total track duration and fusion detection metrics. Classification was performed deterministically using predefined rules described below and summarized in (see Table S5). Here, *d* denotes the total trajectory duration in frames.

Tracks of duration *d* = 1 frame with no detected fusion were classified as transient detections (Type *T*). Tracks with sustained detection (1 < *d* ≤ 3) containing at least one fusion event were classified as rapid fusion events (Type *RF*). Tracks with delayed fusion were classified as recruitment then fusion (Type *R-F*) when *d* > 3 and the time to first fusion exceeded 2 frames.

Tracks representing recruitment followed by dissociation without fusion were classified as Type *R-D* when 2 ≤ *d* < 20 and no fusion was detected. Long-lived recruitment events without fusion were classified as recruitment no fusion (Type *RNF*) when *d* ≥ 20 and no fusion was detected. Fusion trajectories that did not meet the criteria for the *RF or R-F* classes were assigned to the *Other* category.

### Statistics

#### Linear Mixed-effects model with Bonferroni correction

Statistical comparisons were performed using a linear mixed-effects model to account for both experimental conditions and biological replicate effects. For each investigated variable (i.e. eGFP intensity, number of internalized particles, mean step lengths, etc.) a linear mixed-effects model was fitted with the experimental serum condition as a fixed effect and biological replicates as a random intercept. Model fitting was performed using restricted maximum likelihood. Fixed effect estimates and their covariance matrix were extracted from the fitted model, and pairwise comparisons between experimental conditions were conducted using linear contrasts of the fixed effects. To control for multiple tests, p-values were adjusted using Bonferroni correction and used to assess significance throughout.

#### One-way ANOVA with Tukey’s honestly significant difference

Statistical tests of changes in viability were performed using a one-way ANOVA test with a subsequent Tukey’s honestly significant difference (HSD) test, to perform pairwise comparisons of the sample means.

#### Pairwise t-tests with Benjamini-Hochberg correction

To assess the isolated effects of lipid formulation, serum treatment, and pH on membrane fusion metrics, we performed pairwise comparisons restricted to groups differing by exactly one experimental factor. Each experimental group was defined by a combination of lipid type (MC3 or SM102), serum treatment (none, FBS, or human serum), and pH (5.5, 6.5, or 7.4). Metric values (binding probability, fusion efficiency, partial-fusion probability) were computed per technical replicate (n = 3) for each condition × pH combination. For each valid pair of groups differing in only one experimental factor (e.g., MC3 vs SM102 at fixed serum and pH), we applied Welch’s t-test. Raw p-values were corrected for multiple comparisons using the Benjamini-Hochberg procedure to control the false discovery rate at q < 0.05. Comparisons involving simultaneous changes in multiple factors of the design vector were excluded to avoid confounding. Groups with fewer than 5 observations were excluded from analysis.

