## supplementary information for "Protein corona reshapes membrane fusion competence, intracellular trafficking and functional response of SORT LNPs"

[1]Department of Chemistry & Nanoscience Center, University of Copenhagen, Denmark. [2]Center for 4D cellular dynamics, Department of Chemistry, University of Copenhagen, Denmark. [3]Novo Nordisk Center for Optimised Oligo Escape, Department of Chemistry, University of Copenhagen, Denmark. [4]Sino Danish Center for Education and Research (SDC), University of Chinese Academy of Sciences, China. [5]Novo Nordisk Foundation Center for Protein Research, University of Copenhagen, Denmark.
*For correspondence: email hatzakis@chem.ku.dk


#### Supplementary Figures

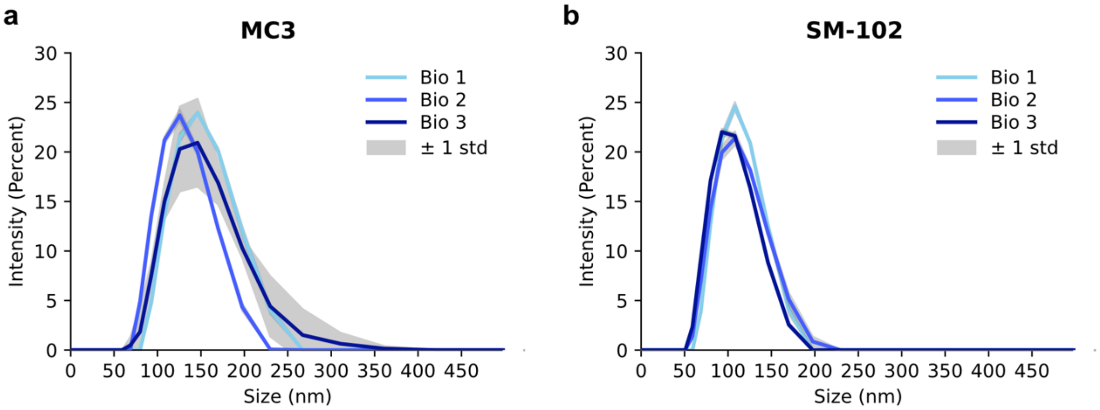


**Figure S1: Dynamic Light Scattering (DLS) size characterization for a,** MC3 and b, SM-102. Size characterization is shown for 3 biological replicates for pristine formulations, with errors as ±1 standard deviation of 3 technical replicates.

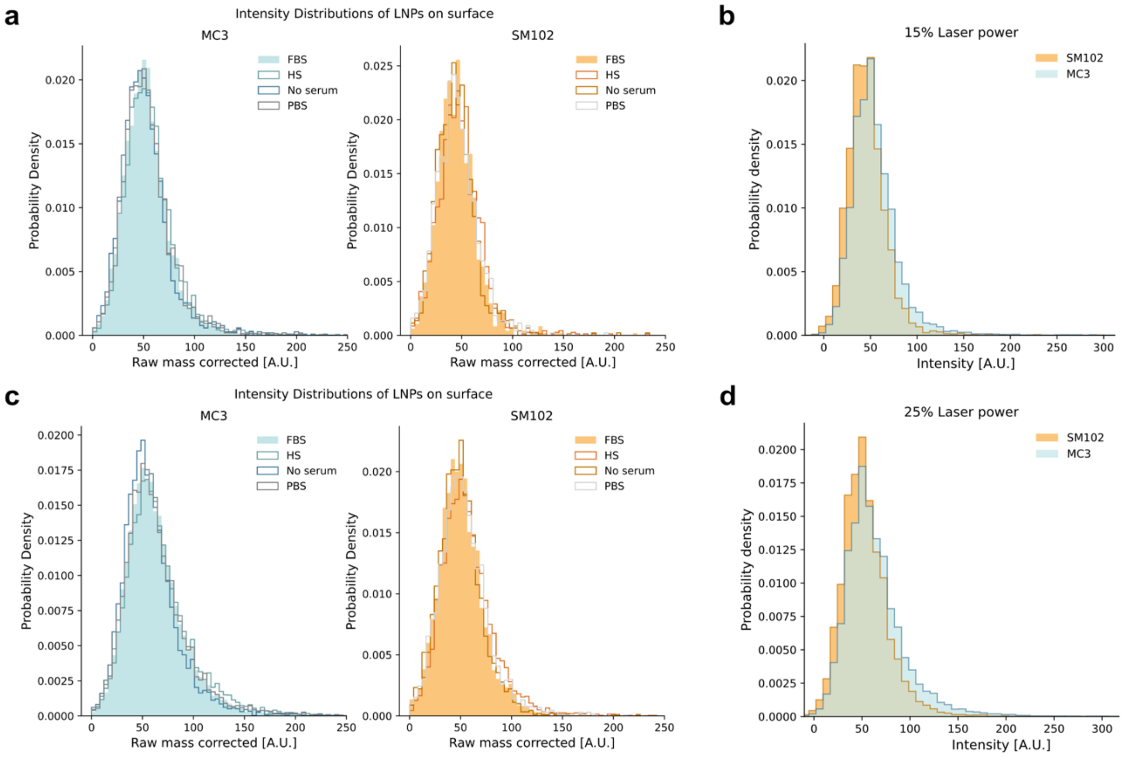


**Figure S2: Intensity distributions of single LNPs on a surface.** Doughnut corrected integrated intensity distributions of single LNPs at 15% laser power (**a-b**) and 25% laser power (**c-d**). **a** and **c**, Intensity distributions shown for MC3 (left, blues) and SM-102-based (right, oranges) particles, with the investigated serum conditions color-coded as described in the legend. Generally, pre-incubation with serum proteins does not affect intensities. **b** and **d,** Comparison of MC3 (blue) and SM-102 (orange) based particles. MC3 particles have a slightly higher intensity, indicating slightly bigger particles as expected from dynamic light scattering measurements (Figure S1).[1]

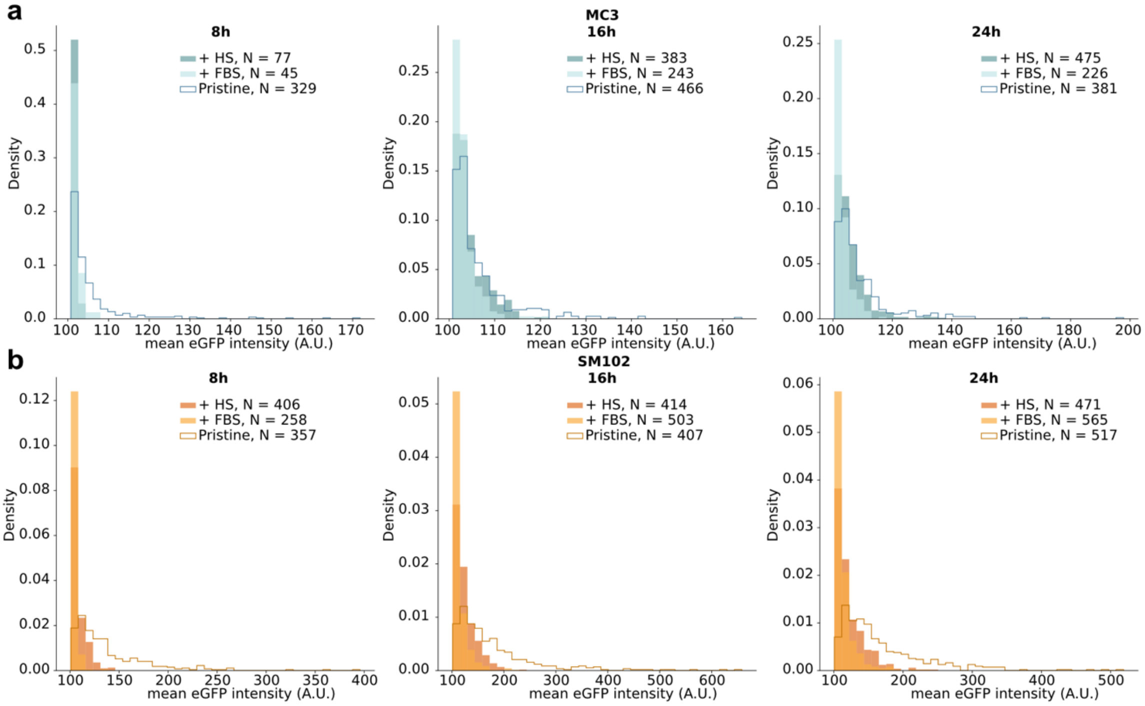


**Figure S3: Distributions of mean eGFP intensities per Jurkat cell for a, MC3 and b, SM-102 based particles.** The distributions are shown after incubation with SORT LNPs for 8h, 16h and 24h, with the indicated serum pre-incubation. For MC3; +FBS light blue, +HS dark blue, pristine blue outline and for SM-102; +FBS yellow, + HS orange and pristine orange outline. Number of cells per condition is indicated in the legend (N). The distributions contain mean eGFP intensities only from eGFP positive cells, explaining the large difference in N for MC3 based particles at 8h.

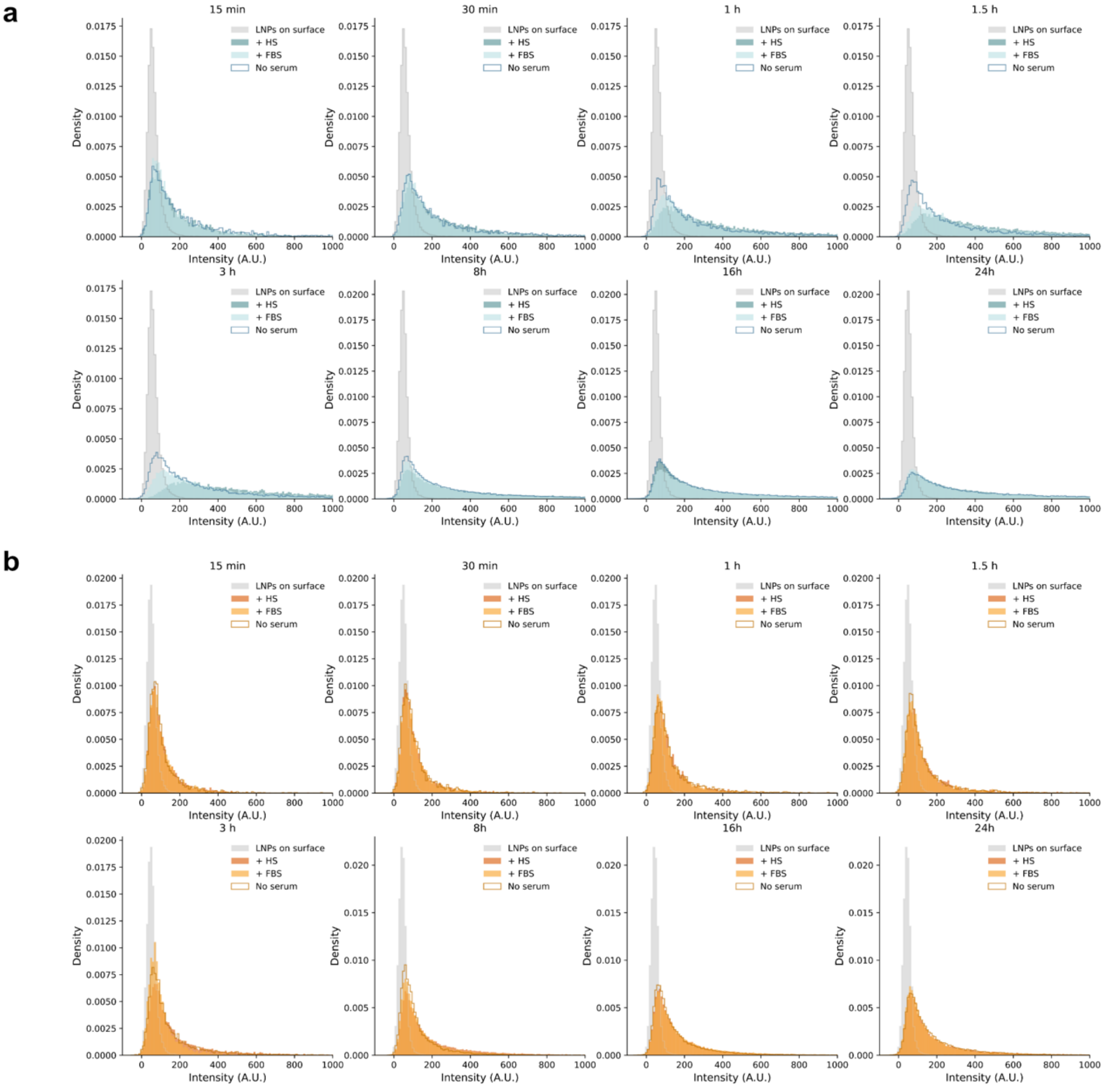


**Figure S4: Intensity distributions of surface bound SORT LNPs (grey) versus SORT LNP detection intensities in HeLa cells.** The intensities are shown for **a,** MC3 and **b,** SM-102 for all timepoints, with the PC pre-incubation indicated in legends.

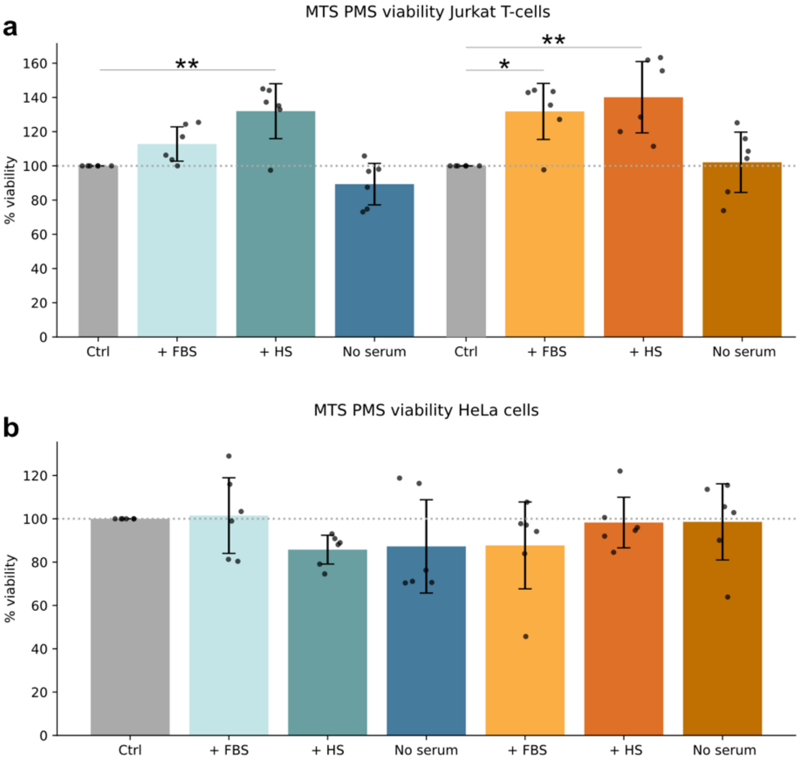


**Figure S5: MTS-PMS viability in a, Jurkat T-cells and b, HeLa cells after 24h exposure to SORT LNPs with varying PC pre-incubation. Bars are means of and errors are standard deviation of biological replicates, with each point denoting a biological replicate. S**ignificance evaluated by a one-way ANOVA (significant p-value $< 0.05$ for a, and non-significant p-value $> 0.05$ for b). Significant for a, was subsequently tested by Tukey’s HSD test, with differences compared to non-treated control cells indicated. * p-value $< 0.05$, ** p-value $< 0.005$, if nothing indicated p-value was non-significant (p-value $\geq 0.05$).

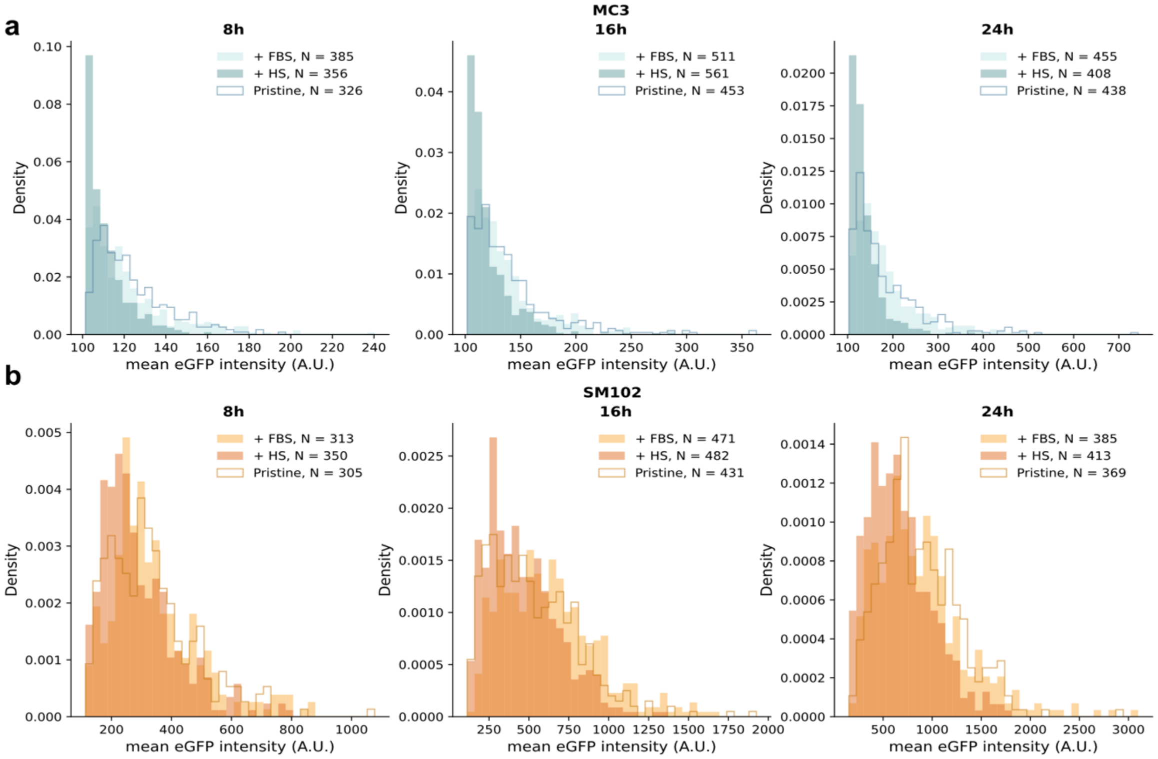


**Figure S6: Distributions of mean eGFP intensities per HeLa cell for a, MC3 and b, SM-102 based particles.** The distributions are shown after incubation with SORT LNPs for 8h, 16h and 24h, with the indicated serum pre-incubation. For MC3; +FBS light blue, +HS dark blue, pristine blue outline and for SM-102; +FBS yellow, + HS orange and pristine orange outline. Number of cells per condition is indicated in the legend (N).

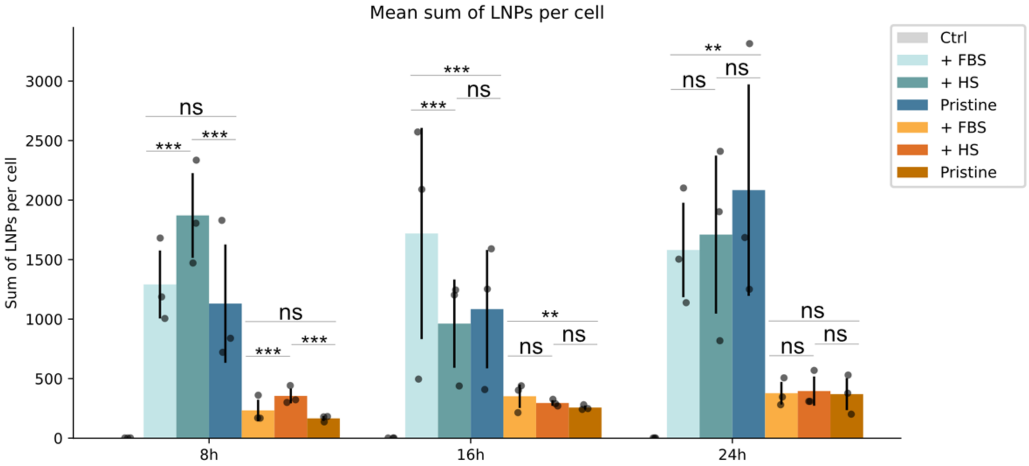


**Figure S7: Mean number of SORT LNPs per HeLa cell.** Bars are grouped by incubation time; 8h, 16h or 24h incubation for MC3 (blues) or SM-102 (oranges) SORT LNPs. Serum pre-incubation is indicated in the legend. Non-treated control cells are indicated in grey. Bars are means of biological replicates, with each point denoting a biological replicate. Error bars depict standard deviation across biological replicates, with significance evaluated by a mixed-effects model, with Bonferroni correction for multiple p-values (see materials and methods). **pval<0.005, ***pval<0.0005 and ns = non-significant. N = 3 biological replicates per condition.

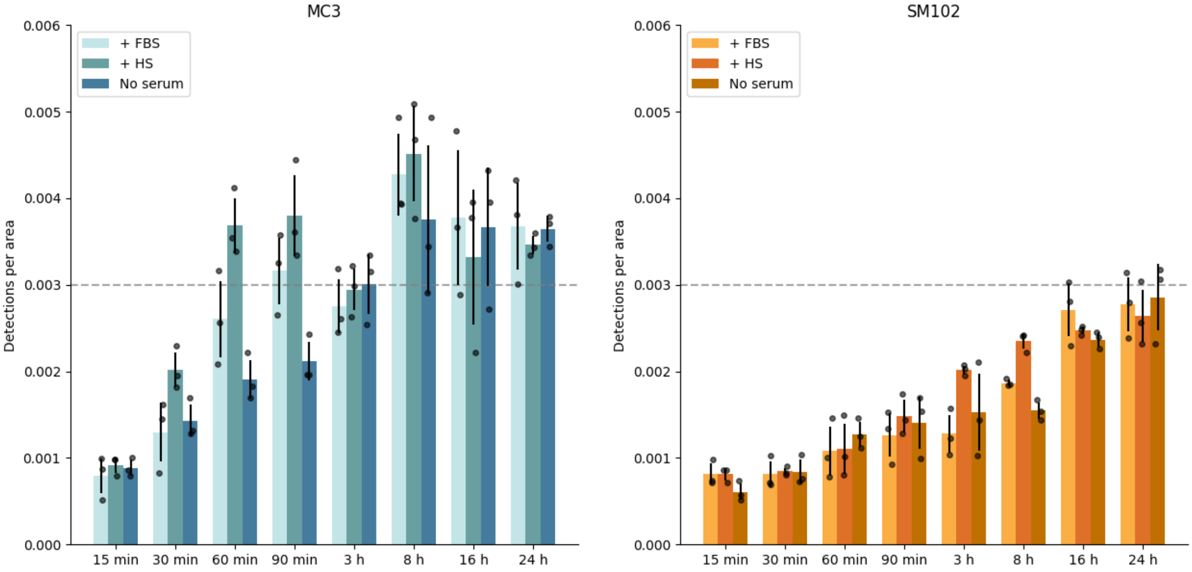


**Figure S8: LNP detections per area in HeLa cells.** Sum of SORT LNPs per cell divided by the cell mask area, averaged across conditions over the indicated incubation times, for MC3 (left) and SM-102 (right). PC conditions are indicated in the legend. Bars are means of biological replicates, with each point denoting a biological replicate. Error bars depict standard deviation across biological replicates. Vertical line at 0.003 detections per area to guide the comparison between conditions.

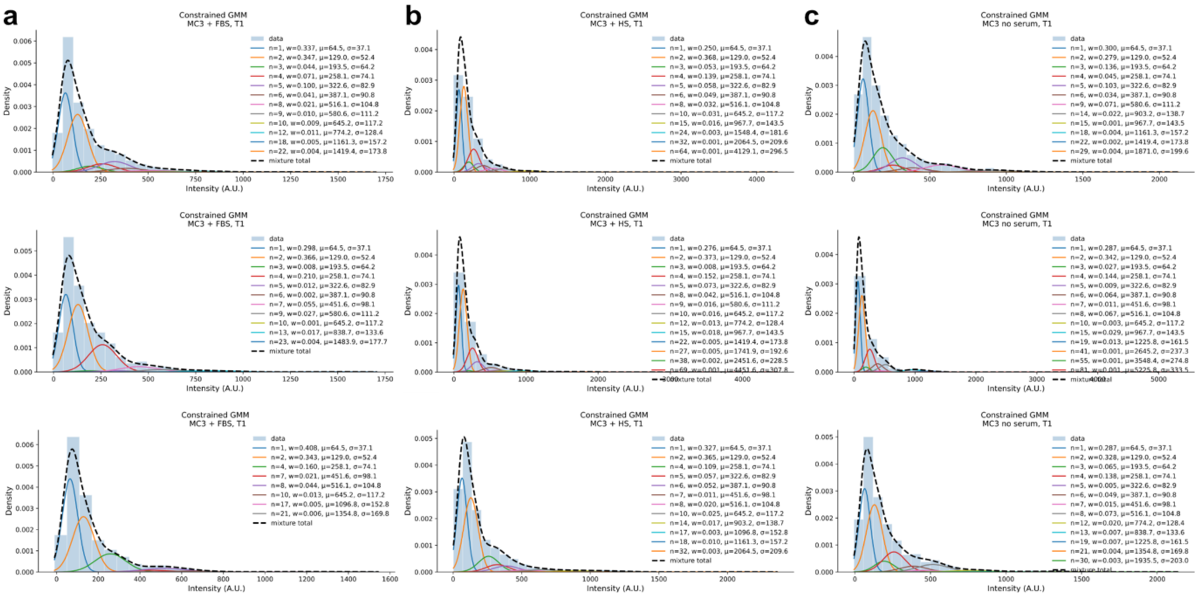


**Figure S9: Determination of number of LNPs per detection with a Gaussian Mixture Model (GMM).** Approach to determine number of SORT LNPs per detection at all conditions, shown here for MC3 particles at 15 min incubation for a, + FBS pre-incubated particles, b, + HS pre-incubated particles and c, pristine particles. In short, the intensity distribution from the surface bound single SORT LNPs were fitted to the intercellular intensity distribution using a GMM, with the mean number of particles per detection given as the weighted mean of the GMM, accounting for 99.99% of the mixture weight. For a full method description, see Materials and Methods.

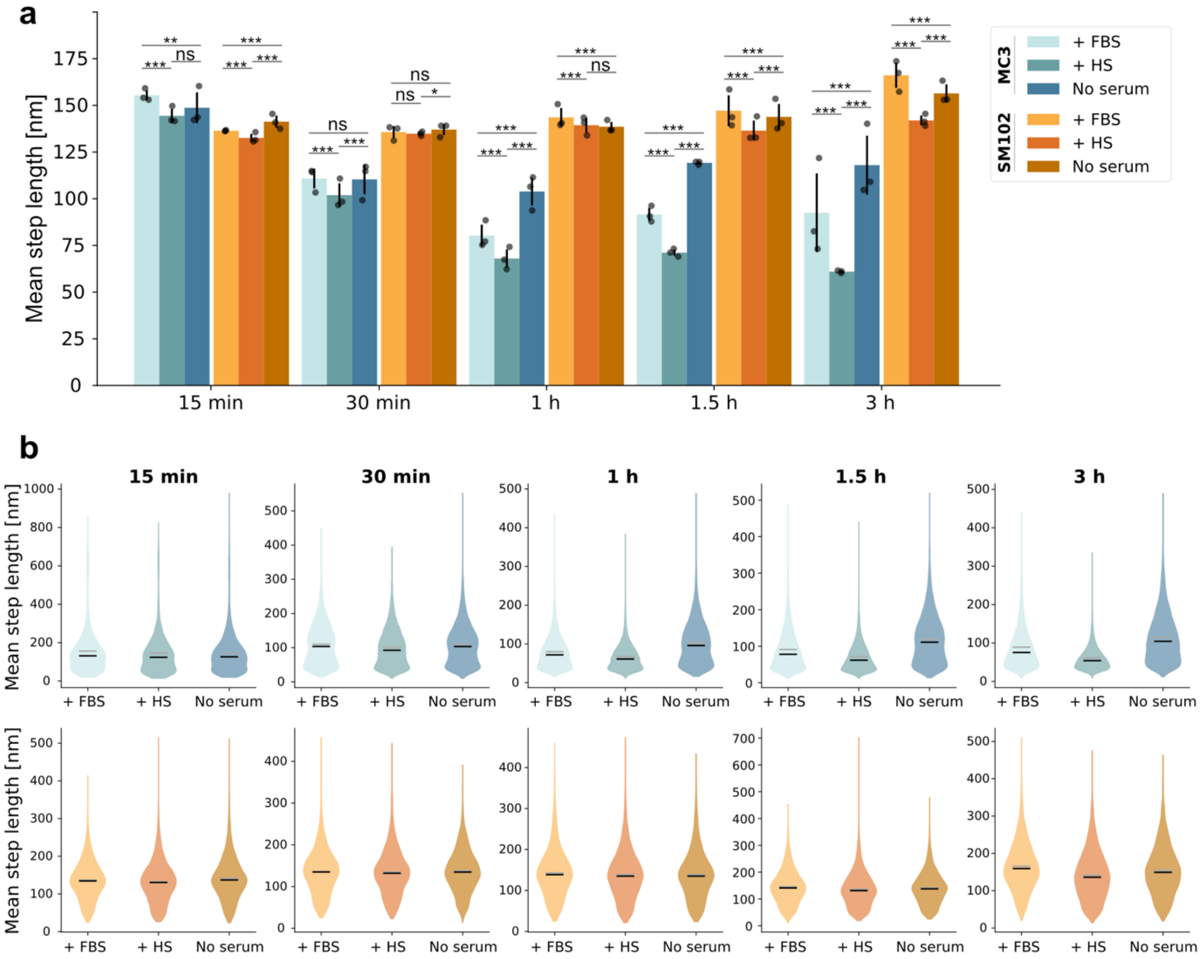



**Figure S10: Mean step lengths of SORT LNPs in HeLa cells, all timepoints, showing significant effects of both ionizable lipid and protein corona assembly. a,** Bars of mean particle step length at early timepoints (15 min, 30 min, 1 hour, 1.5 h and 3 h), for MC3 (blues) and SM-102 (oranges) based particles, with indicated PC pre-incubation. Bars are means of biological replicates, with each point denoting a biological replicate. Error bars depict standard deviation across biological replicates, with significance evaluated by a mixed-effects model, with Bonferroni correction for multiple p-values (see materials and methods). *pval<0.05, **pval<0.005, ***pval<0.0005 and ns = non-significant. N = 3 biological replicates per condition, with n = ~300 to 500 cells per condition. **b,** Mean step length particle distributions, underlying the data in **a.** Means are indicated in grey and medians in black.

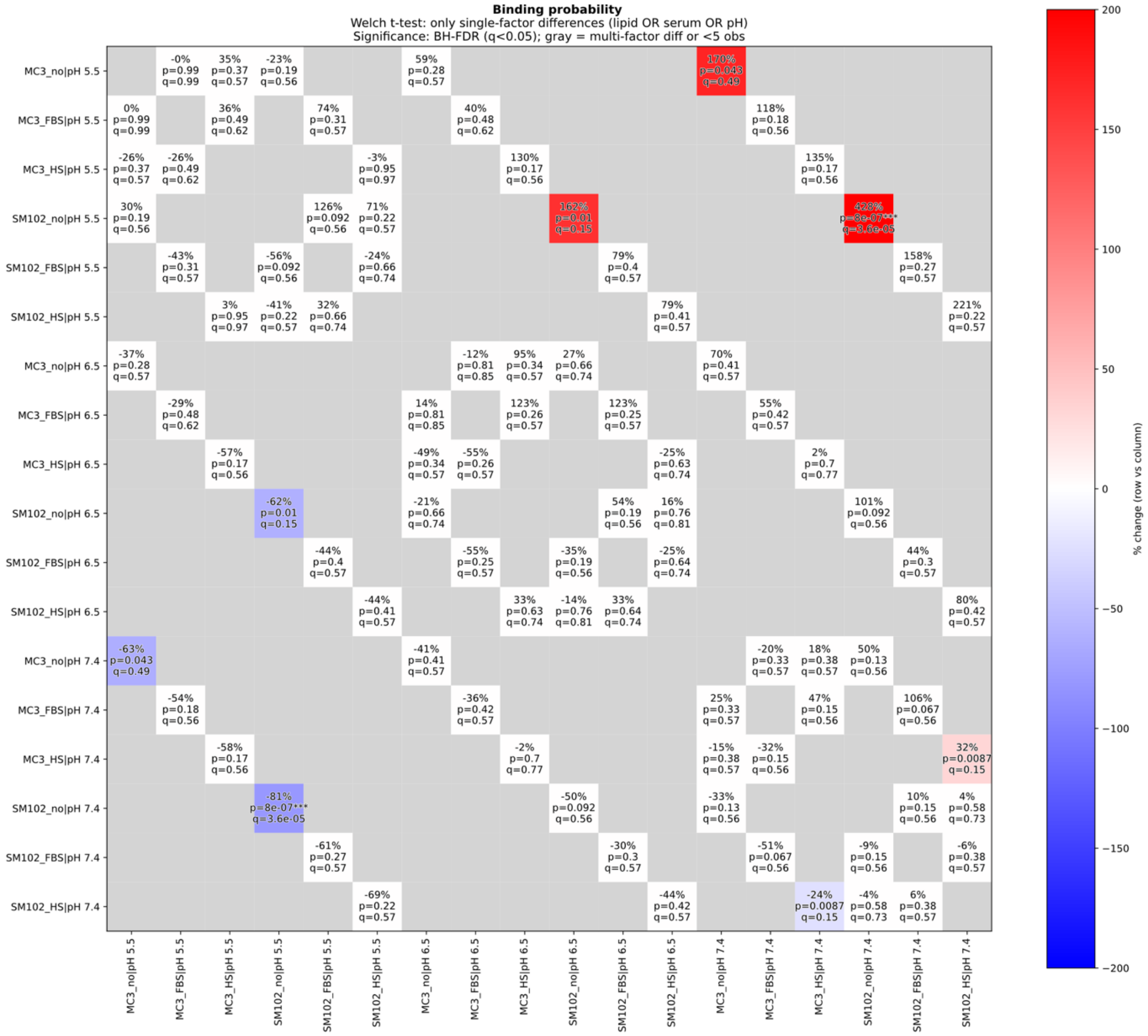


**Figure S11: Significance matrix over differences in binding probability.** Conditions are compared pairwise with a Welch’s t-test to assess the isolated effects of lipid formulation, serum pre-incubation and pH on membrane fusion. The p-values where corrected using a Benjamini-Hochberg procedure. Groups with fewer than 5 observations are excluded from analysis. Colour bar indicates the percentage change in partial fusion probability and is only coloured for comparisons with significance p-value $> 0.05$.

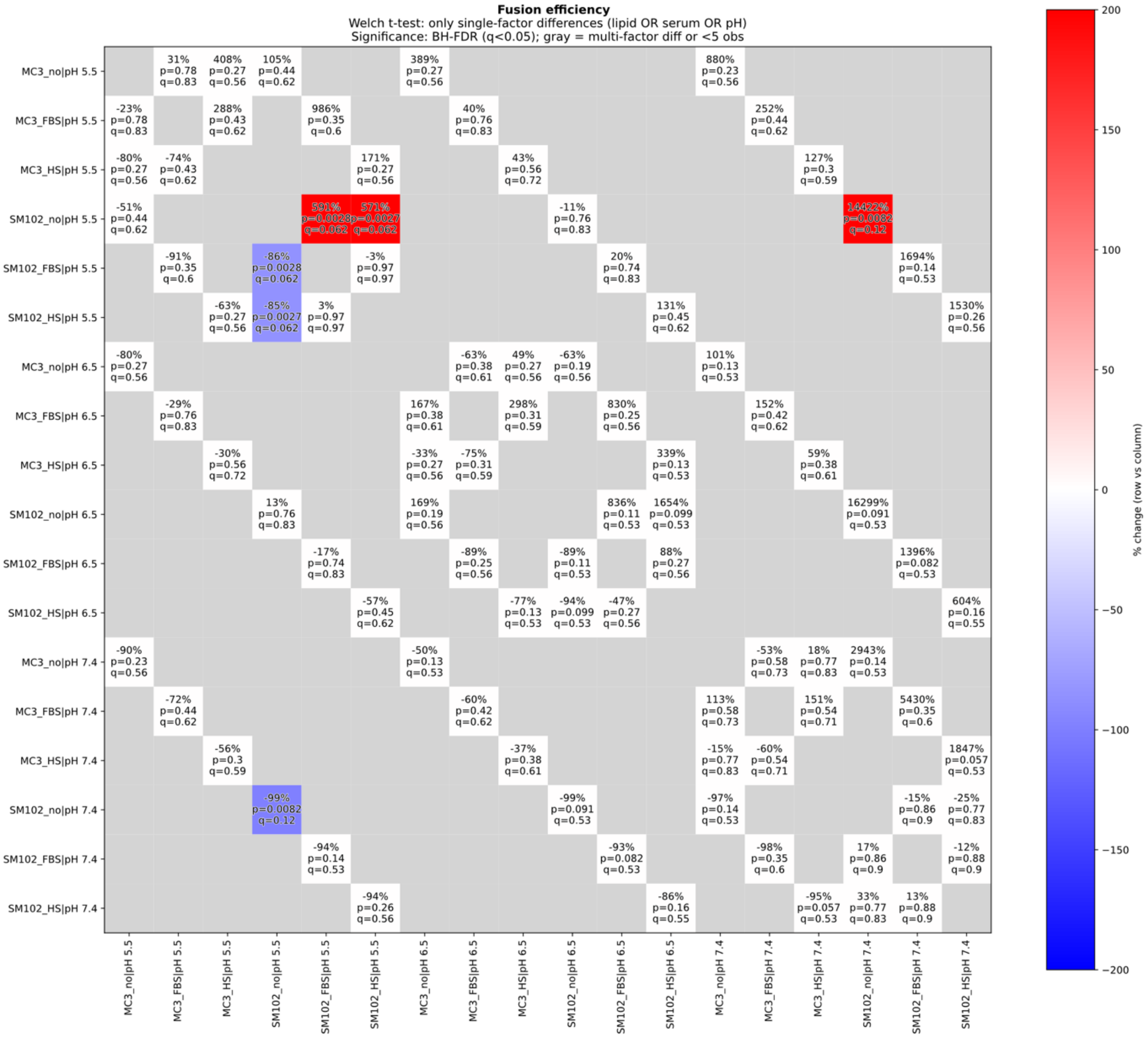


**Figure S12: Significance matrix over differences in fusion efficiency.** Conditions are compared pairwise with a Welch’s t-test to assess the isolated effects of lipid formulation, serum pre-incubation and pH on membrane fusion. The p-values where corrected using a Benjamini-Hochberg procedure. Groups with fewer than 5 observations are excluded from analysis. Colour bar indicates the percentage change in partial fusion probability and is only coloured for comparisons with significance p-value $> 0.05$.

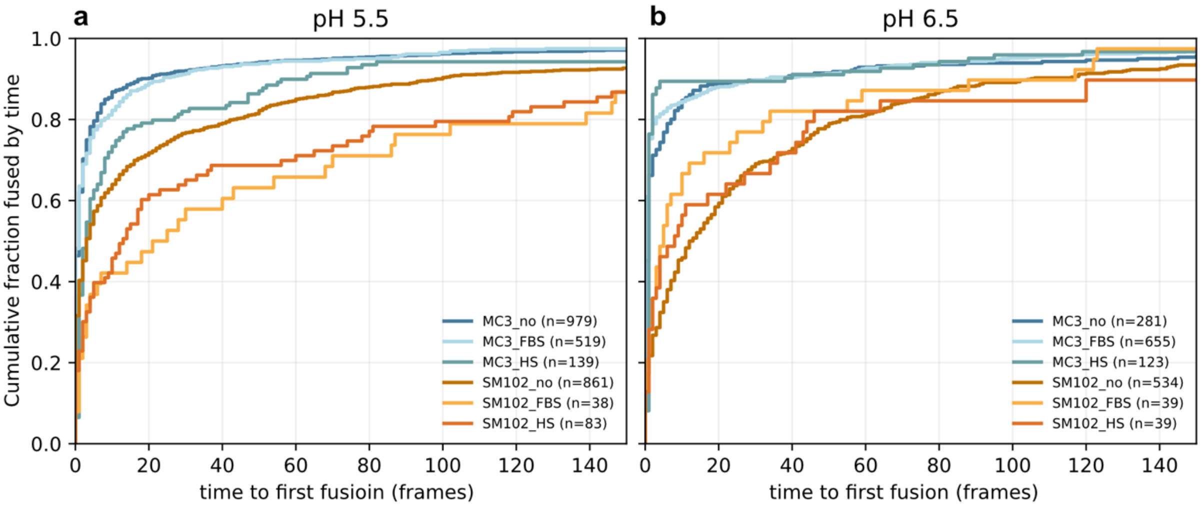


**Figure S13: Empirical Cumulative Density Function (ECDF) of time to first fusion event.** The ECDF of fraction of fusion events over time for all investigated SORT LNP formulation (MC3; blues and SM-102; oranges) at different PC pre-incubation conditions (Pristine; dark blue and brown, +FBS; light blue and yellow, +HS; green-blue and orange) at pH **a,** 5.5 and **b,** 6.5.

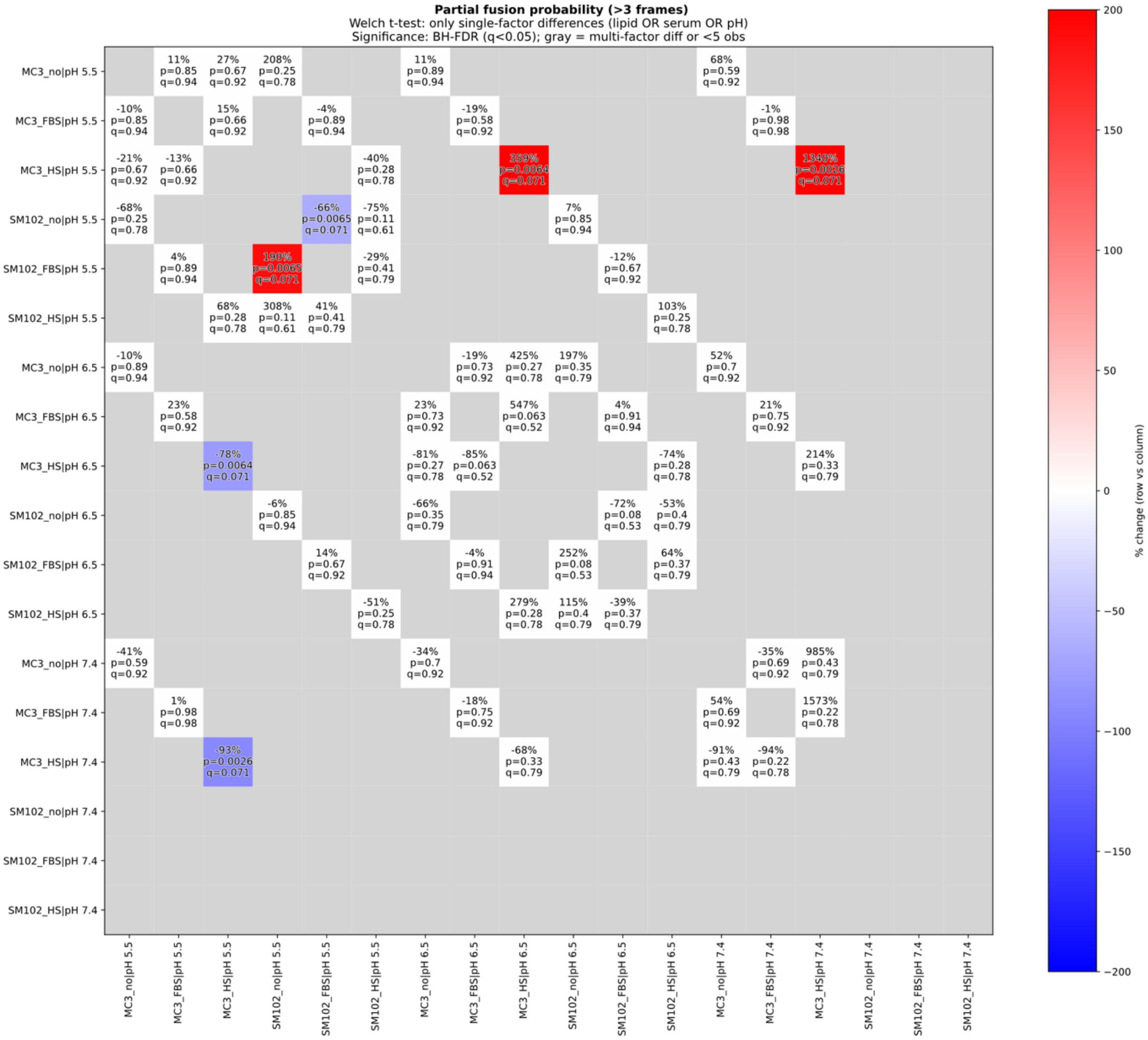


**Figure S14: Significance matrix over differences in partial fusion probability.** Conditions are compared pairwise with a Welch’s t-test to assess the isolated effects of lipid formulation, serum pre-incubation and pH on membrane fusion. The p-values where corrected using a Benjamini-Hochberg procedure. Groups with fewer than 5 observations are excluded from analysis. Colour bar indicates the percentage change in partial fusion probability and is only coloured for comparisons with significance p-value > 0.05.

### Supplementary Tables

| ***Lipid components*** | | **Molar ratio [%]** |
| --- | --- | --- |
| *Formulation 1* | *Formulation 2* | |
| *MC3* | SM-102 | 45 |
| *DSPC* | DSPC | 9 |
| *Cholesterol* | Cholesterol | 34.47 |
| *DMG-PEG2000* | DMG-PEG2000 | 1.35 |
| *ATTO655-DOPE* | ATTO655-DOPE | 0.18 |
| *DOPS* | DOPS | 10 |

*Table S1: Spleen targeting DOPS SORT LNP lipid formulation molar ratios.*

| ***Formulation*** | **Replicate** | **Mean size** | **PI** | **EE (%)** |
| --- | --- | --- | --- | --- |
| *MC3* | Biological 1 | 141.8 nm | 0.03186 | 107.11 ± 0.17 |
| | Biological 2 | 121.8 nm | 0.01907 | 91.54 ± 0.34 |
| | Biological 3 | 138.2 nm | 0.05525 | 94.52 ± 0.10 |
| *SM-102* | Biological 1 | 106.4 nm | 0.01594 | 105.20 ± 0.01 |
| | Biological 2 | 103.3 nm | 0.03177 | 101.33 ± 1.21 |
| | Biological 3 | 97.23 nm | 0.04535 | 100.24 ± 0.15 |

*Table S2: SORT LNP characterization across formulations and biological replicates. Mean size and polydispersity index (PI) is derived from the mean Intensity by DLS (Figure S1). Encapsulation efficiency (EE) is measured by Quant-it$^{TM}$ RiboGreen RNA Assay Kit by Triton X100 disruption. See materials and methods.*

| ***Feature*** | **Description** |
| --- | --- |
| *Photometric mass* | Integrated particle intensity within the detection region |
| *Peak signal intensity* | Maximum pixel intensity associated with the particle |
| *Eccentricity* | Shape anisotropy |
| *Radius (x axis)* | Particle radius along the horizontal image axis |
| *Radius (y-axis)* | Particle radius along the vertical image axis |
| *Background-corrected mass* | Raw photometric mass after background subtraction |
| *Track duration* | Total length of the particle trajectory (frames) |
| *Radius of gyration* | Spatial extend of the particle intensity distribution |

*Table S2: Frame-level features used for burst classification.*

| ***Model*** | **Split** | **Accuracy** | **F1** | **Precision** | **Recall** | **Log-loss** |
| --- | --- | --- | --- | --- | --- | --- |
| *RF + CNN* | Train | 0.960 | 0.929 | 0.942 | 0.916 | 0.2651 |
| *RF + CNN* | Test | 0.950 | 0.912 | 0.915 | 0.910 | 0.3039 |
| *RF Only* | Coss-val | 0.707±0.007 | 0.040±0.034 | - | - | 0.6065±0.008 |

*Table S3: Performance of burst detection models. The RF+CNN ensemble metrics are reported for both training and held-out test sets. The RF-only baseline was evaluated using cross-validation.*

| ***Class*** | **Label** | **Key criteria** |
| --- | --- | --- |
| *Type T* | Transient detection | $d = 1$, no fusion |
| *Type RF* | Rapid fusion | $1 < d \leq 1$, with fusion |
| *Type R-F* | Recruitment, then fusion | $3 > d$, delayed fusion |
| *Type R-D* | Recruitment, then dissociation | $2 \leq d < 20$, no fusion |
| *Type RNF* | Recruitment, no fusion | $d \geq 20$, no fusion |
| *Other* | - | Fusion event; criteria unmet |

*Table S4: Summary of trajectory classification.*
